# Getting the whole earthworm picture: biologically informed evaluation of image classification

**DOI:** 10.64898/2026.12.02.770209

**Authors:** Dev Mehrotra, Marta Sancho Vittrup, Zixuan He, Martin Holmstrup, Quentin Geissmann

## Abstract

1. Reliable species identification is essential for biodiversity monitoring, yet identifying earthworms remains labour-intensive and dependent on specialist taxonomic expertise, particularly for juveniles. Automated image-based identification could substantially improve the processing of biodiversity samples, but its potential for distinguishing multiple earthworm species and developmental stages remains insufficiently established. Here, we investigate the feasibility of automated earthworm identification and the biological and technical factors determining its reliability.
2. We release a new specimen-linked image dataset of earthworms collected in Denmark, comprising 6,191 reference images from 1,105 individuals representing three genera, eight species-level categories and two genus-only juvenile groups. An independent collection of 296 individuals, representing six of the eight species-level categories, was photographed using two acquisition systems. We evaluated three deep-learning architectures for simultaneous classification of genus, species and developmental stage. Through controlled experiments, we examined the contribution of visual information, biological training coverage and classifier transferability across acquisition conditions.
3. ConvNeXt achieved high classification performance, with individual-level macro-F1 scores of 0.977 for genus, 0.906 for six shared species categories and 0.835 for developmental stage. Substantial species-level performance was retained on an independent collection of specimens (macro-F1 = 0.721) under comparable imaging conditions. We further found that species recognition remained effective after retraining on greyscale images, whereas incomplete developmental-stage representation substantially reduced classification performance for some taxa. Changes in image acquisition caused pronounced declines in classification performance, although feature-space adaptation partially recovered performance.
4. Our findings demonstrate that standardised photographs can support accurate identification of multiple earthworm taxa and developmental stages, and could assist biodiversity monitoring. We also establish a biologically informed evaluation framework for identifying the conditions under which automated identification remains reliable. The associated dataset, annotations, trained models and reproducible analysis workflows are publicly available to support automated earthworm identification and broader biodiversity-monitoring applications.

## 1 Introduction

Earthworms contribute to soil functioning through organic matter decomposition, nutrient cycling, soil-structure formation and the regulation of water movement (Blouin et al., 2013). Their effects on plant production and other ecosystem processes vary with environmental conditions and earthworm community composition (van Groenigen et al., 2014; Fonte et al., 2023). Differences among species and functional groups in feeding and burrowing activities make taxonomic composition an important component of earthworm biodiversity assessment (Blouin et al., 2013; Huang et al., 2020). Initiatives such as Soil BON Earthworm seek to improve the standardisation and comparability of earthworm observations across space and time (Ganault et al., 2024). However, identifying the resulting specimens remains labour-intensive and dependent on specialist expertise. For Lumbricidae, morphological species identification relies on diagnostic characters, including reproductive structures that are absent or incompletely developed in juveniles, and some morphologically similar adults represent distinct genetic lineages (Richard et al., 2010; James et al., 2010; Pérez-Losada et al., 2009). DNA barcoding can assist in identifying juveniles and resolving cryptic taxa, but requires laboratory processing, sequencing and suitable reference libraries (Richard et al., 2010; Jänsch et al., 2025). These requirements can add costs and logistical constraints to routine specimen-level identification. Image-based methods that complement morphological and molecular approaches could therefore help address a practical constraint on earthworm biodiversity research.

Standardised photography and machine learning could increase the throughput of specimen identification (Wäldchen and Mäder, 2018; Blair et al., 2024). Automated imaging has already demonstrated value in terrestrial invertebrate research: BIODISCOVER combined specimen handling, photography and classification (Ärje et al., 2020), while EntoScan and ScannerVision illustrate the wider development of reproducible imaging infrastructure for arthropod research (Baghooee et al., 2026; Ong et al., 2025). Previous earthworm studies have demonstrated the feasibility of image-based identification. Andleeb et al. (2021) developed a system for recognising *Eisenia fetida* against other earthworms from 2,012 images, reporting an F1-score of 0.92 on an external validation dataset. This demonstrated that photographs can support targeted earthworm recognition, but the binary task did not address discrimination among several closely related species or the separate identification of adults and juveniles.

The British Earthworm Image Recognition Project extended the scope to 21 species, reporting an image library of 11,827 photographs and 650 specimens identified to species level (Brown, 2024). Its initial classifier nevertheless achieved 42% overall image-level accuracy, with six species never correctly identified, and the project identified image backgrounds and uneven species representation as potential concerns. More recently, Malewski et al. (2025) reported accuracies reaching 100% when classifying three taxonomic groups representing different genera using texture features from flatbed-scanned specimens. Although that study discussed developmental changes in texture, its principal classification benchmark used a restricted set of taxonomic groups and mature specimens rather than jointly evaluating genus, species and adult–juvenile predictions. These studies differed substantially in taxonomic resolution, biological coverage and image-acquisition procedures, so their numerical scores cannot be interpreted as a direct ranking of classifiers. These studies demonstrate that earthworms can be identified from images, but leave open how reliably classifiers perform across biological groups and acquisition conditions.

It remains unclear whether standardised photographs support accurate *multispecies* identification alongside developmental-stage classification, and under what conditions this performance is maintained. This distinction matters particularly for juveniles: a model may learn to recognise adult morphology without acquiring enough information to distinguish the same taxa before reproductive characters develop. Moreover, high accuracy in a restricted taxonomic task does not establish the utility of a classifier for a more diverse collection, while poor accuracy in another dataset does not identify the underlying source of failure. Despite these advances, earthworm image classification remains at an early stage of methodological development. Previous evaluations have established the feasibility of selected tasks but have not systematically distinguished the effects of reduced visual information, missing biological groups and acquisition differences. Moving beyond isolated benchmarks requires controlled experiments that distinguish these limitations and inform decisions about specimen collection, imaging protocols and classifier adaptation.

Similar evaluation challenges arise in ecological computer vision. Repeated photographs of one individual are not independent biological observations, and separating images rather than individuals between training and evaluation can overstate generalisation (Roberts et al., 2017). Differences between image sources may also produce distribution shifts that compromise otherwise accurate classifiers, as shown in wildlife imaging and other biodiversity applications (Beery et al., 2018; Koh et al., 2021; Norman et al., 2023; Fujisawa et al., 2023; Sierra et al., 2025). Importantly, biological and technical changes require different responses. If the images lack relevant visual information, increasing the number of similar photographs may be insufficient. If juveniles of a particular species are absent from training, an apparent effect of missing developmental-stage coverage may be confounded with the reduction in sample size. If acquisition hardware or lighting changes, a decline in accuracy may reflect a mismatch between imaging workflows rather than a lack of taxonomic information in the new photographs. Evaluation procedures must therefore distinguish these mechanisms before classification scores can inform practical decisions.

We address three questions. First, which visual properties are sufficient for learning genus, species and developmental-stage distinctions? Earthworm images contain pigmentation, body proportions, local segmental patterns and externally visible reproductive structures, but the relative contribution of different visual representations remains unclear (Richard et al., 2010; Jänsch et al., 2025). Retraining classifiers on images with altered colour, spatial detail or spatial organisation can assess which information remains learnable, rather than merely testing the response of a fixed model to degradation. Second, does incomplete species–stage representation cause losses beyond those expected from fewer training examples? Comparing targeted exclusions with removals matched for both specimen and image counts can address this distinction and inform the allocation of collection and annotation effort. Third, can taxonomic predictions transfer between acquisition workflows, and can calibration recover performance without retraining the original classifier? Photographing the same individuals with different systems controls specimen identity, while evaluating feature-space adaptation on held-out individuals tests whether improved representation alignment leads to better identification (Sun et al., 2016; Hoerl and Kennard, 1970).

Here, we present a systematic investigation of automated earthworm identification using a newly developed specimen-linked image resource spanning two acquisition campaigns in Denmark. Our 2025 reference subset comprises 6,191 images of 1,105 individuals, representing three genera, eight resolved species-level categories and two genus-only juvenile groups. In 2026, an independent collection of 296 individuals was photographed using both the original higher-resolution (HR) imaging workflow and an alternative lower-resolution (LR) workflow. To our knowledge, this is the first earthworm image-classification study to integrate deep-learning-based genus, species and developmental-stage prediction with controlled experiments on visual-information sufficiency, species–stage training coverage and cross-acquisition generalisation.

Our principal methodological contribution is a biologically informed experimental design that distinguishes the consequences of missing species–stage representation from those of reduced training-set size, evaluates acquisition-associated performance losses while controlling specimen identity, and assesses whether feature-space calibration can recover classification on held-out individuals without retraining the original encoder or heads. These experiments identify conditions that affect the reliability of automated earthworm identification. Alongside these methodological advances, we release the specimen-linked dataset (Mehrotra et al., 2026a), trained models (Mehrotra et al., 2026b) and accompanying software (Mehrotra, 2026) as resources for earthworm biodiversity research.

## 2 Materials and methods

### 2.1 Dataset acquisition, identification and preprocessing

Earthworms were photographed from 2 September to 4 November 2025 and from 3 to 16 September 2026. Specimens were collected from (1 *×* 1 *×* 0.5) m soil excavations by sieving and hand sorting, then identified by taxonomic experts before imaging. Each specimen received a unique identifier linking repeated images to taxonomic and developmental-stage labels. These are expert-assigned reference labels rather than independently verified molecular species identities (Supporting Information S2).

We distinguish 2025 HR (reference acquisition), 2026 HR (same camera and lens) and 2026 LR (alternative acquisition). The HR/LR labels refer to native image resolution and correspond to Canon/USB identifiers in the underlying data. Figure 1 summarises collection, preprocessing, classification and the experimental design.

**Figure 1:**
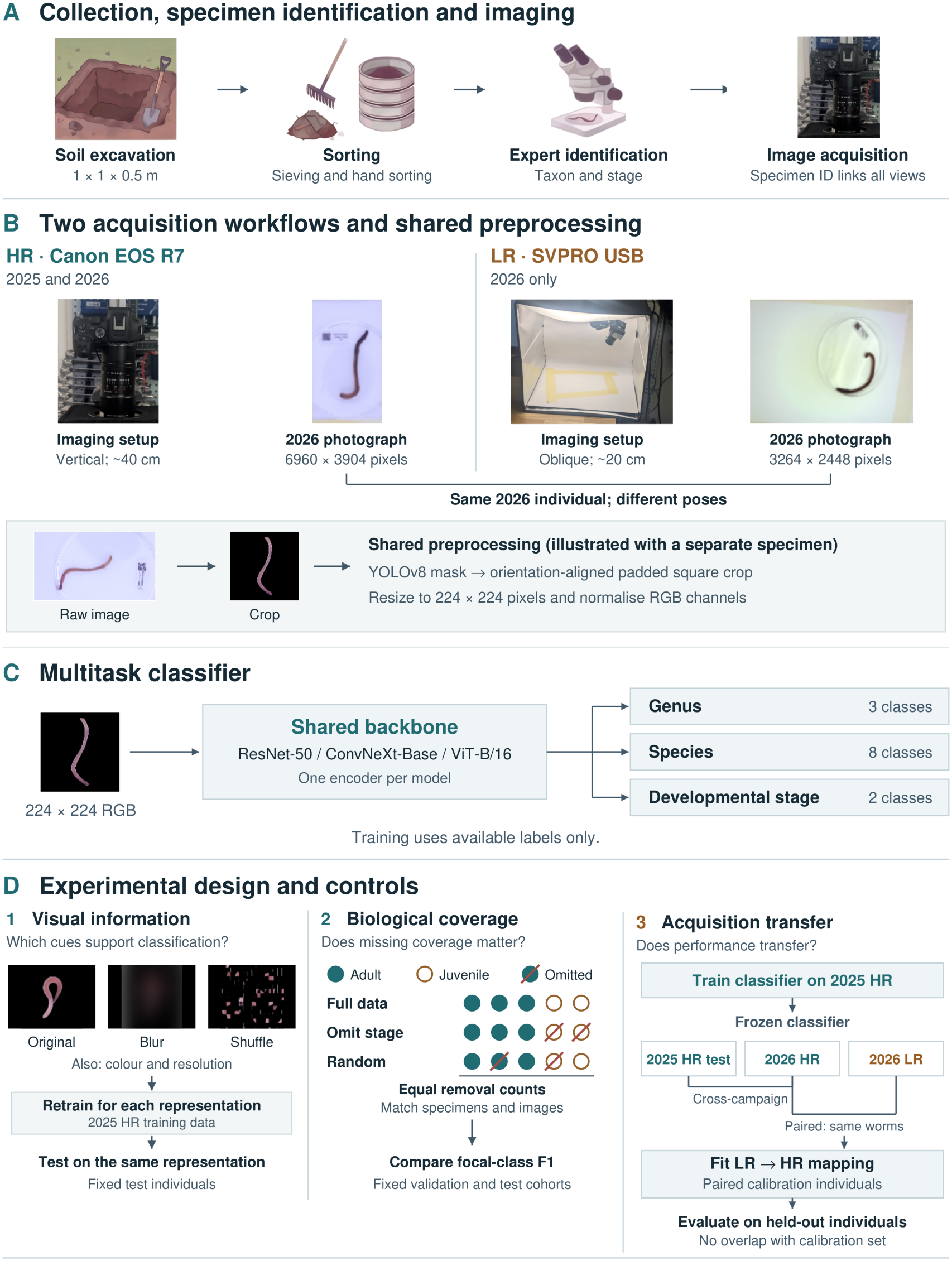
Specimen acquisition, multitask classification and experimental design. (A) Collection, expert identification and imaging, linked by specimen ID. (B) Higher-resolution (HR) and lower-resolution (LR) acquisition workflows, with paired photographs of one 2026 individual and shared preprocessing illustrated using a separate specimen. (C) A shared backbone with three classification heads; supervision depends on label availability. (D) Controlled experiments on visual information (retraining on altered representations), biological coverage (targeted and count-matched random removals) and acquisition transfer (frozen-model evaluation and calibration on disjoint individuals). The symbols in D2 are schematic, not sample counts.

The 2025 reference subset was partitioned by individual into training (3,996 images; 718 earthworms), validation (921; 166) and testing (1,274; 221), with no shared individuals. It includes 282 adults and 823 juveniles. The 2026 cohort includes 148 adults and 148 juveniles; six of the eight resolved species categories and both genus-only juvenile groups are represented. *Lumbricus castaneus* and *L. festivus* are absent in 2026. We retain the operational *Lumbricus terrestris/herculeus* category (James et al., 2010). Unresolved juveniles contribute to genus and stage supervision and evaluation, but not to species-level scoring. Species performance therefore applies only to specimens with resolved reference labels. Taxon–stage support is given in Table S5.

### Acquisition systems

The HR system used a Canon EOS R7 and Laowa 100 mm macro lens, vertically above the specimen at approximately 40 cm (6960*×*3904 pixels). The LR system used an SVPRO USB webcam with a variable-focal-length macro lens, positioned obliquely at approximately 20 cm (3264*×*2448 pixels). Exposure also differed between HR campaigns. Because the systems differed in optics, lighting, geometry and working distance, we evaluate complete imaging workflows rather than resolution in isolation. Equipment and capture settings are documented in S2 (Table S2; Figure 1B), consistent with the importance of documenting biodiversity imaging systems (Darras et al., 2024).

### Segmentation and input preparation

A custom-trained YOLOv8 model (Jocher et al., 2023) generated specimen masks; the largest connected foreground component was retained and extracted as an orientation-aligned padded square crop. All 9,273 retained segmented images were visually inspected for acceptable extraction. Crops were resized by bilinear interpolation to 224 *×* 224 pixels without stretching the specimen’s aspect ratio, and normalised with RGB means (0.485, 0.456, 0.406) and standard deviations (0.229, 0.224, 0.225). Figure S1 illustrates preprocessing; S2 gives further details. Evaluation is conditional on the retained images (Table 1). The paired 2026 cohort comprises 293 individuals represented in both streams, matched by specimen identity rather than pose or capture time.

**Table 1:**
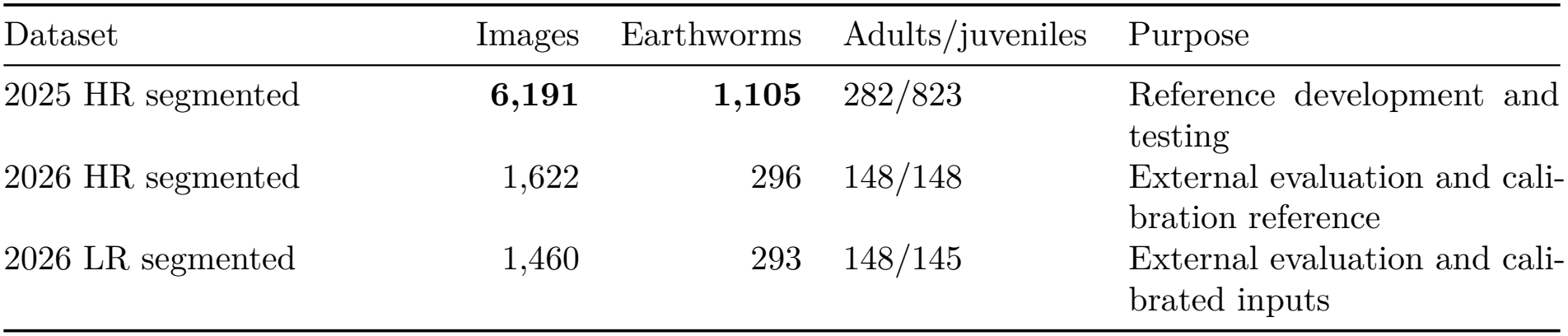
Dataset scopes and analysis roles. Counts follow combined metadata and frozen manifests; adult/juvenile counts are earthworms. Species-labelled support is smaller (Supplementary Table S5).

### 2.2 Multitask classification and visual-information experiments

We evaluated three backbones pretrained on ImageNet (Deng et al., 2009) (ResNet-50, ConvNeXt-Base and ViT-B/16; He et al., 2016; Liu et al., 2022; Dosovitskiy et al., 2021), each with separate heads for genus, species and developmental stage (Figure 1C). The tasks were jointly optimised without hierarchical consistency constraints. Weighted cross-entropy used inverse-frequency class weights calculated from distinct training individuals, normalised within each task, and task weights of 1.0, 0.5 and 2.0, respectively. Only images with a reference label for a given task contributed to its loss; tasks without labelled examples in a batch were omitted from loss normalisation. Losses were computed over images, so individuals with more views could contribute more frequently. Full loss definitions are in S4.

The released training implementation uses PyTorch (Paszke et al., 2019); its analysis dependencies include scikit-learn (Pedregosa et al., 2011). Training used GenomeDK (GenomeDK, 2026), AdamW (Loshchilov and Hutter, 2019), learning rate 3 *×* 10*^−^*^4^, weight decay 10*^−^*^4^, batch size 256 and up to 200 epochs. Horizontal and vertical flips each had probability 0.5, and random rotation had configured magnitude 270*^◦^*. Checkpoints were selected by minimum validation loss evaluated every five epochs. Each architecture used 30 seeds on the same individual split (S4). ConvNeXt was selected using the internal 2025 HR test benchmark, supported by the validation-loss ranking. The 2026 acquisitions provide external evaluation; descriptive projections use seed 2340 selected by validation loss alone.

### Visual-information transformations

We retrained classifiers after applying silhouettes, greyscale conversion, Gaussian blur, downsampling or patch shuffling to both training and evaluation images (Figure 1D1). Gaussian blur used *σ* = 64*p/*100 pixels for configured severity *p*; downsampling reduced the number of retained pixels per side before restoration to 224. Patch grids ranged from 2 *×* 2 to 16 *×* 16. Combined conditions applied blur before greyscale conversion or a fixed seeded 16 *×* 16 patch permutation; no sharp content was restored. Zero-blur values came from standalone controls. S4 specifies the transformations. Hard predictions were aggregated by majority vote (ties resolved by label order), with separate individual macro-F1 scores for genus, stage and eight-category species classification. These experiments test learnable information, not degradation of a fixed classifier.

### 2.3 Biological coverage and matched removals

To separate the effect of missing biological coverage from the effect of having fewer training examples, we compared targeted species–stage omissions with removals matched for individual and image counts (Figure 1D2).

We investigated incomplete species–stage representation for the three species with resolved labels for both adults and juveniles: *Allolobophora chlorotica*, *Aporrectodea longa* and *Ap. rosea*. For each of the six species–stage combinations, we compared the full-training reference with (i) removal of all training earthworms in the focal species–stage group and (ii) three random removals from the same species that matched the number of removed earthworms and images while retaining representatives of both developmental stages. All 18 controls matched both counts exactly and were fixed across seeds (selection procedure in S4).

The experiment comprised 25 conditions: one full-data reference, six species–stage exclusions and 18 matched random controls. Each condition was trained with 30 seeds using a batch size of 16, including the corresponding full-data reference. The batch-256 architecture benchmark was not used for these contrasts (Supporting Information S4). The original class vocabularies, class weights calculated on the complete training dataset, and validation and test individuals were held fixed. Importantly, validation data retained examples of the excluded stage. Thus, the intervention removed that group from gradient-based training, not from all stages of model development.

We averaged predicted class probabilities across usable views to obtain one prediction per earthworm. For each focal species, we calculated one-versus-rest F1 for the target species and its genus on the complete eligible test cohort and separately within the omitted and retained developmental-stage cohorts. False positives from all other eligible taxa were retained. Stage-restricted cohorts include all eligible taxa of the relevant stage. Genus and species positives represent different populations (S4).

For seed *s* and scored class *k*, we quantified the additional effect of removing the biological group relative to the three count-matched random controls as

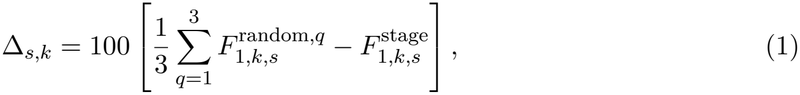

expressed in percentage points. Positive values indicate lower F1 following species–stage removal than following count-matched random removal. Additional exploratory development-set exclusions, including removal of a species’ only resolved stage, are described in Supporting Information S4 (Figure S7). When a design removed a species from the model’s output vocabulary, species-level F1 was not estimable. The main biological-coverage figure does not include developmental-stage-head performance.

### 2.4 Acquisition differences and calibration

All 90 reference checkpoints were evaluated without weight updates (Figure 1D3). Genus and developmental-stage scores used the full vocabularies. The primary species comparison scored the six shared categories: *Allolobophora chlorotica*, *Aporrectodea caliginosa*, *Ap. longa*, *Ap. rosea*, *Ap. tuberculata* and *Lumbricus terrestris/herculeus*. The two species absent in 2026 were excluded from the 2025 evaluation population, but all eight classifier outputs were retained; predictions to either excluded species remained errors. Secondary fixed-eight scores are described in S3. We also compared HR and LR on the same 293 paired individuals.

For task *t*, individual *i*, stream *c* and image *j*, let **p***_icj_*^(t)^ be the predicted class probabilities.

One decision per earthworm was obtained as

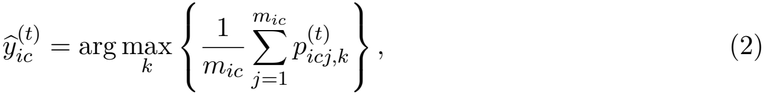

where *m_ic_* is the number of retained views. This differs from majority voting in the visual experiments. Averaging features before classification is not equivalent to averaging probabilities (S7; Figure S4).

### Feature-space calibration

We calibrated LR features towards the 2026 HR distribution using frozen ConvNeXt representations. Each individual centroid is the mean of its 1,024-dimensional image embeddings. We compared mean shift, correlation alignment (CORAL; Sun et al., 2016), paired ridge regression (Hoerl and Kennard, 1970) and orthogonal Procrustes (Schönemann, 1966). CORAL uses shrinkage covariance estimates (Ledoit and Wolf, 2004) and does not require paired identities; ridge and Procrustes require correspondence. The geometric methods retain the original encoder and classification heads. Feature correction combines a global mean shift with a transformation within a shared PCA subspace, preserving the orthogonal residual of the centred features. PCA rank was fixed at eight, the largest supported by the smallest calibration set of five individuals. Rank and regularisation were specified in the analysis configuration, not selected by outer-fold F1. A supervised ridge-head comparator uses both-camera features and taxonomic labels to replace the original heads. Biological metadata guide group-balanced sampling for all methods. Mathematical definitions and fitting procedures are in S5. We quantify alignment using original-space cosine distance; UMAP projections (McInnes et al., 2018) are descriptive (S6; Figures S5 and S8).

### Calibration transfer and calibration-set size

The 293 paired earthworms were assigned to five taxon–stage-stratified folds (58, 58, 61, 58 and 58 individuals). PCA, scaling and mappings were fitted exclusively on complementary folds (232 or 235 individuals); held-out LR predictions were pooled across folds before scoring each seed. Within-species, cross-species and species-excluded mappings assessed calibration transfer, not recognition of species absent from classifier training. Mixed-cohort class F1 includes false positives from all eligible held-out groups (S5).

Within each calibration pool, nested group-balanced subsets of 5, 10, 20, 50 and 100 individuals were sampled in three deterministic repetitions; complete pools were evaluated once. The basis and map were refitted for each subset, and repeated estimates averaged within seed. The fixed-rank analysis limits variation in dimensionality; an adaptive-rank sensitivity analysis allows rank to increase with sample size (S6). Both designs also vary biological composition, since five individuals cannot cover all eight biological groups.

### Evaluation metrics and uncertainty

Macro-F1 is the unweighted mean of class F1, *F*_1_ = 2*TP/*(2*TP* + *FP* + *FN*), with undefined scores set to zero. All primary metrics use one decision per individual. Seed means and standard deviations describe fitting variability; 95% bootstrap intervals use 2,000 stratified specimen resamples, averaging scores over fitted seeds within resamples (Efron, 1979). Resampling is stratified by taxon–stage for biological removal and by task class for acquisition/calibration, with shared individuals in paired comparisons. Intervals condition on the observed cohort, fitted networks and maps, and the three fixed removal subsets; they do not describe variation across new populations or acquisition settings. S3 and S7 document scoring, uncertainty and aggregation sensitivity.

### 2.5 Data and code availability

The specimen-linked earthworm image dataset, segmentations and associated metadata are publicly available on Zenodo (Mehrotra et al., 2026a); the analysis subsets are defined in Table 1 and Supporting Information. The separate model-weight archive (Mehrotra et al., 2026b) contains the trained segmentation model and an RGB ConvNeXt-Base classifier (seed 2340).

The source code and configurations accompanying this study are archived on Zenodo as release v1.0.4 (Mehrotra, 2026) and maintained on GitHub (https://github.com/darsa-group/worm-species).

Reproducing the complete set of training experiments requires retraining the remaining classifiers.

## 3 Results

### 3.1 The two-year image dataset

The 2025 HR reference dataset comprised 6,191 segmented images from 1,105 earthworms, with repeated views linked to individual identifiers (Table 1). It included three genera, eight resolved species-level categories and two genus-only juvenile groups. The 2026 campaign added 296 different earthworms, each photographed using HR and LR acquisition systems. The paired acquisition dataset comprised 293 individuals with images from both systems. The 2025 common-six species evaluation comprised 114 test earthworms (677 images), whereas the full eight-category species evaluation comprised 116 test earthworms (687 images).

### 3.2 Multitask classification and visual information

On the 2025 HR reference test set, ConvNeXt achieved individual-level macro-F1 scores of 0.977 for genus, 0.906 for the six species categories shared across acquisition streams, and 0.835 for developmental stage. Common-six species macro-F1 was 0.816 for ViT and 0.846 for ResNet. ConvNeXt also had the lowest mean selected validation loss (0.320), compared with 0.385 for ViT and 0.448 for ResNet. These internal results supported selection of ConvNeXt for the subsequent experiments.

The effects of visual transformations differed among prediction tasks (Figure 2). For genus classification, macro-F1 was 0.597 using silhouettes, 0.905 using greyscale and 0.978 using colour images. The corresponding developmental-stage scores were 0.665, 0.792 and 0.832.

**Figure 2:**
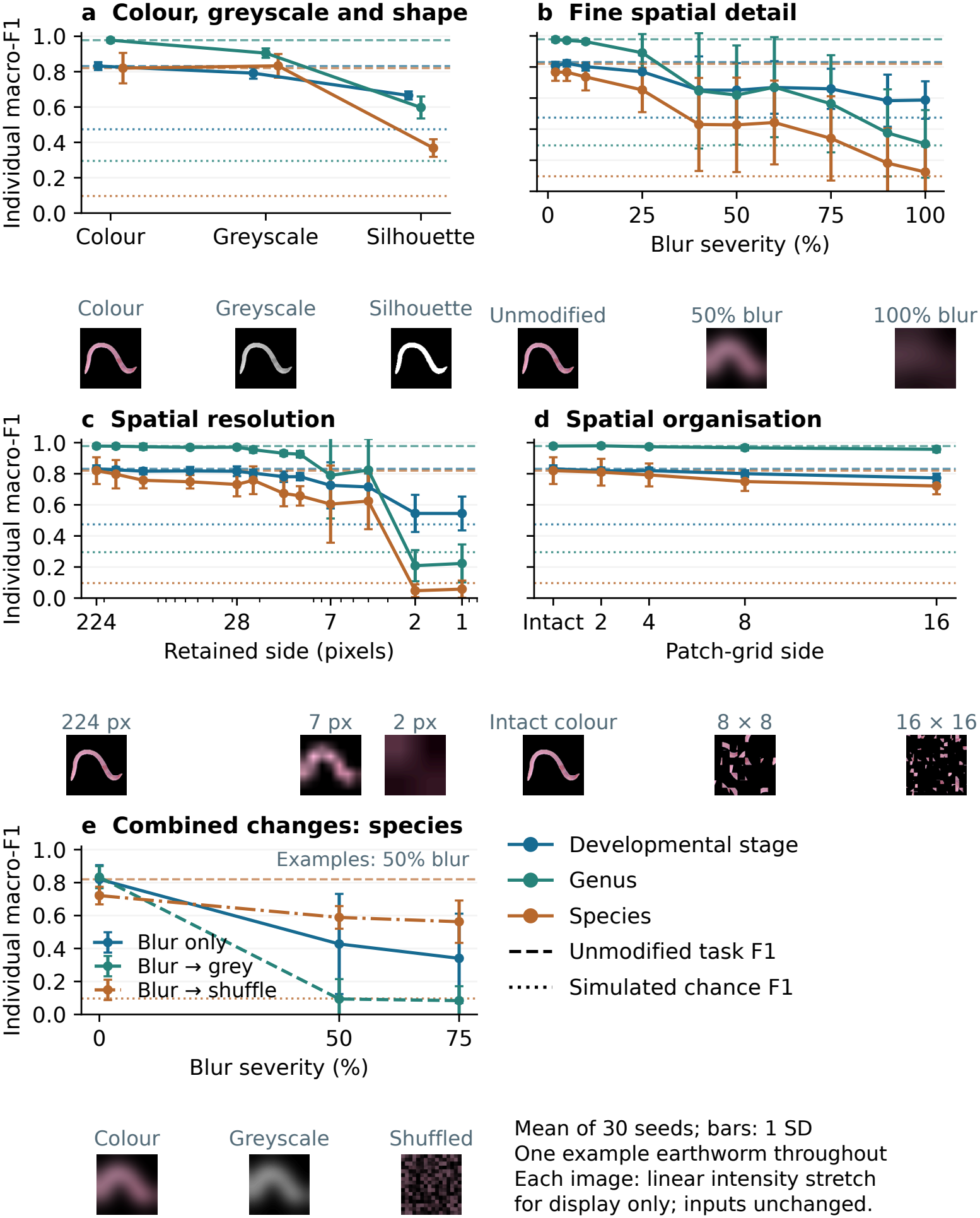
Task-specific visual experiments with retrained ConvNeXt: 221 independent reference earthworms for genus/stage and 116 for eight-category species. (a) Silhouette, greyscale and colour. (b) Gaussian blur, *σ* = 64*p/*100 pixels, where *p* is the configured blur percentage (not percentage of detail removed). (c) Downsampling followed by restoration to 224 pixels. (d) Patch shuffling. (e) Species F1 after blur alone, blur then greyscale, or blur then patch shuffling; zero-blur controls are standalone. Points average 30 seeds; bars show one seed SD. Dashed/dotted lines mark unmodified/simulated-chance task F1. Majority vote gives one decision per earthworm. Examples illustrate each transformation of one held-out earthworm.

For eight-category species classification, scores were 0.368, 0.833 and 0.820, respectively. The mean greyscale-minus-colour species difference was 1.3 percentage points across paired seeds (SD 8.8 percentage points); this descriptive contrast supports neither greyscale superiority nor equivalence. These eight-category species scores have a different scoring population from the common-six reference benchmark and should not be directly equated with its F1 of 0.906. Species classification therefore remained comparatively strong without chromatic information under retraining, whereas genus and stage performance declined relative to colour images.

Different methods of reducing image detail produced distinct responses. At 50% configured Gaussian blur, genus and species macro-F1 were 0.619 and 0.428, respectively. By contrast, downsampling to 56 pixels per side before restoration to 224 *×* 224 yielded genus and species F1 of 0.970 and 0.748; retaining only 14 pixels per side yielded 0.932 and 0.673. Under a 16 *×* 16 patch-grid permutation, genus F1 remained 0.958 and species F1 0.721 despite disruption of the global arrangement.

Combining transformations produced further differences. At 50% blur, species F1 was 0.428 for blurred colour images, 0.094 for blur followed by greyscale conversion and 0.589 for blur followed by a 16 *×* 16 patch permutation. Further details of the visual-transformation experiments are provided in Supporting Information S4.

### 3.3 Recognition after missing biological coverage

Species–stage exclusions produced heterogeneous effects on held-out classification (Figure 3). The clearest reduction occurred when the 84 juvenile *Aporrectodea longa* individuals (455 images) were excluded from training. The species target-class F1 decreased from 0.946 under full-data training to 0.660 after juvenile exclusion. Removing the same number of earthworms and images at random, while retaining both developmental stages, yielded an F1 of 0.884. Thus, excluding juveniles produced an additional 22.4-percentage-point reduction relative to matched random removal (95% paired earthworm-bootstrap interval [13.1, 34.7]; seed SD 12.6 percentage points; 30 seeds).

**Figure 3:**
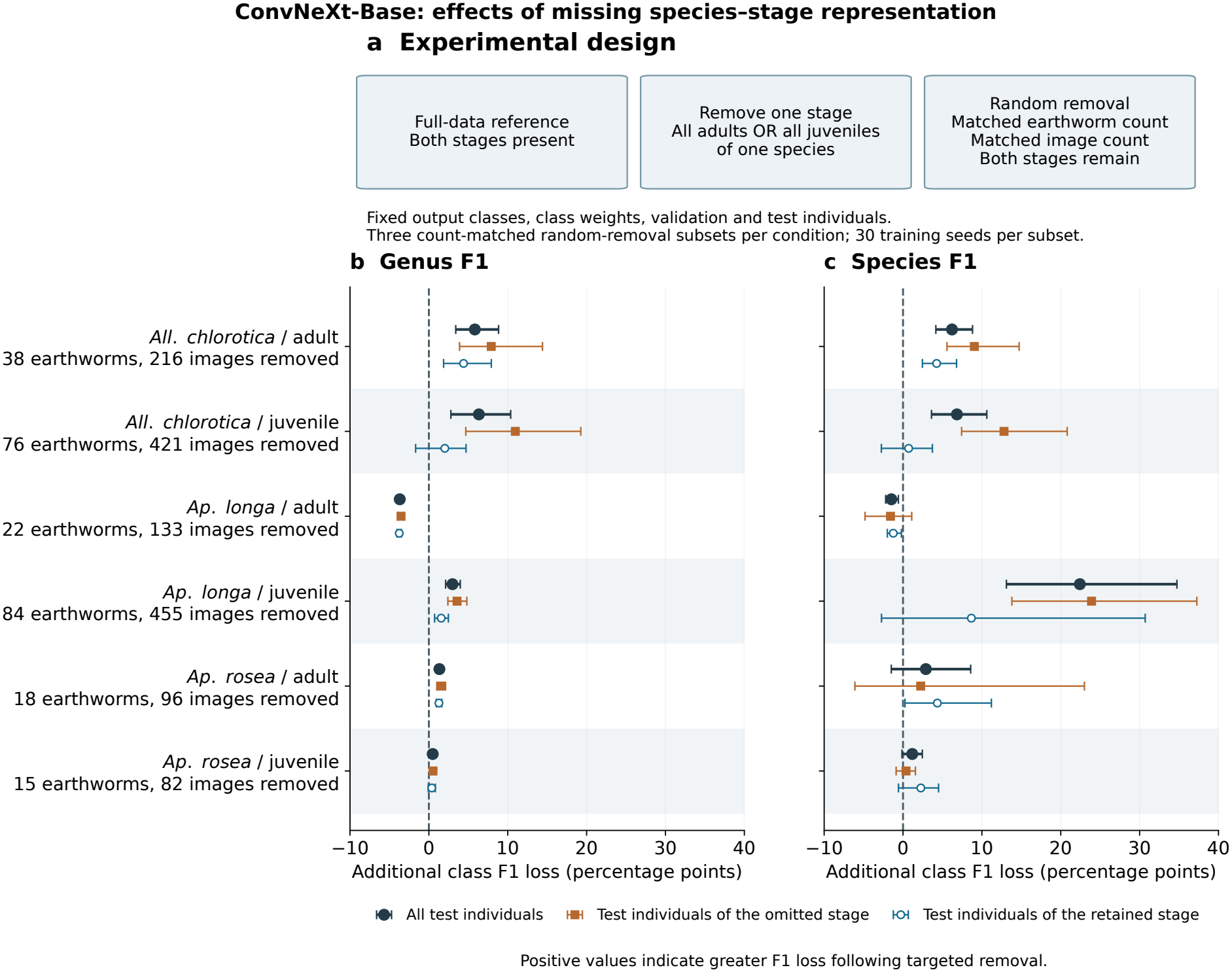
Matched biological-coverage experiments using ConvNeXt-Base. (a) Full-data training, species-stage removal, and three random removals, retaining both stages. Removal counts match at the earthworm and image levels; outputs, class weights, validation/test earthworms, and batch-16 training settings are fixed. (b,c) Additional genus and species target-class F1 loss after stage removal, compared with matched random removal. Filled circles score all test stages; squares and open circles score the omitted and retained stages separately. The complete test cohorts contain 221 genus-labelled or 116 species-labelled earthworms; other eligible taxa contribute potential false positives within each cohort. Row labels give the training stage and the counts removed. Zero denotes equal F1 under the two removal procedures, rather than chance classification. Positive differences denote greater loss after stage removal. Each earthworm supplies one decision. Points average 30 matched seeds; three fixed random-removal subsets are averaged within seed. Whiskers are 95% paired, taxon–stage-stratified earthworm-bootstrap intervals (2,000 resamples), conditional on fitted models/subsets. Genus- and species-level positive populations differ; seed SD is reported separately in the supporting data. Validation still contains the omitted stage. Absolute F1 values are in Supplementary Table S6.

For the same exclusion, the additional genus target-class F1 reduction was 3.0 percentage points ([2.1, 4.0]). The genus and species endpoints had different positive populations: the genus endpoint included 148 congeneric earthworms, whereas the species endpoint included 33 focal individuals. Their effect sizes therefore cannot be interpreted as a direct comparison of robustness on identical positive cases.

Within the stage-specific evaluations, juvenile *Ap. longa* exclusion yielded an additional species F1 loss of 23.9 percentage points for the omitted-stage cohort ([13.8, 37.3]), compared with 8.7 points for the retained-adult cohort ([*−*2.7, 30.7]). The latter interval included zero, and only four test adults belonged to *Ap. longa*. The effects were not uniform across biological groups: excluding juvenile *Allolobophora chlorotica* produced an additional species F1 loss of 6.8 points ([3.6, 10.6]), while excluding adult *Ap. longa* yielded a contrast of *−*1.5 points ([*−*2.2*, −*0.6]), indicating slightly less loss than the matched random removals. Full contrasts, absolute F1 values and group support are provided in Supplementary Table S6.

### 3.4 Acquisition differences and calibration

#### Generalisation across acquisition streams

With species evaluation restricted to the six categories shared by all streams, ConvNeXt individual macro-F1 decreased from 0.906 (95% earthworm-bootstrap interval [0.870, 0.941]) on 2025 HR to 0.721 ([0.673, 0.762]) on 2026 HR and 0.067 ([0.057, 0.080]) on 2026 LR (Figure 4). The 2026-minus-2025 HR difference was *−*18.6 percentage points (95% sampling interval [*−*24.4*, −*13.2]).

**Figure 4:**
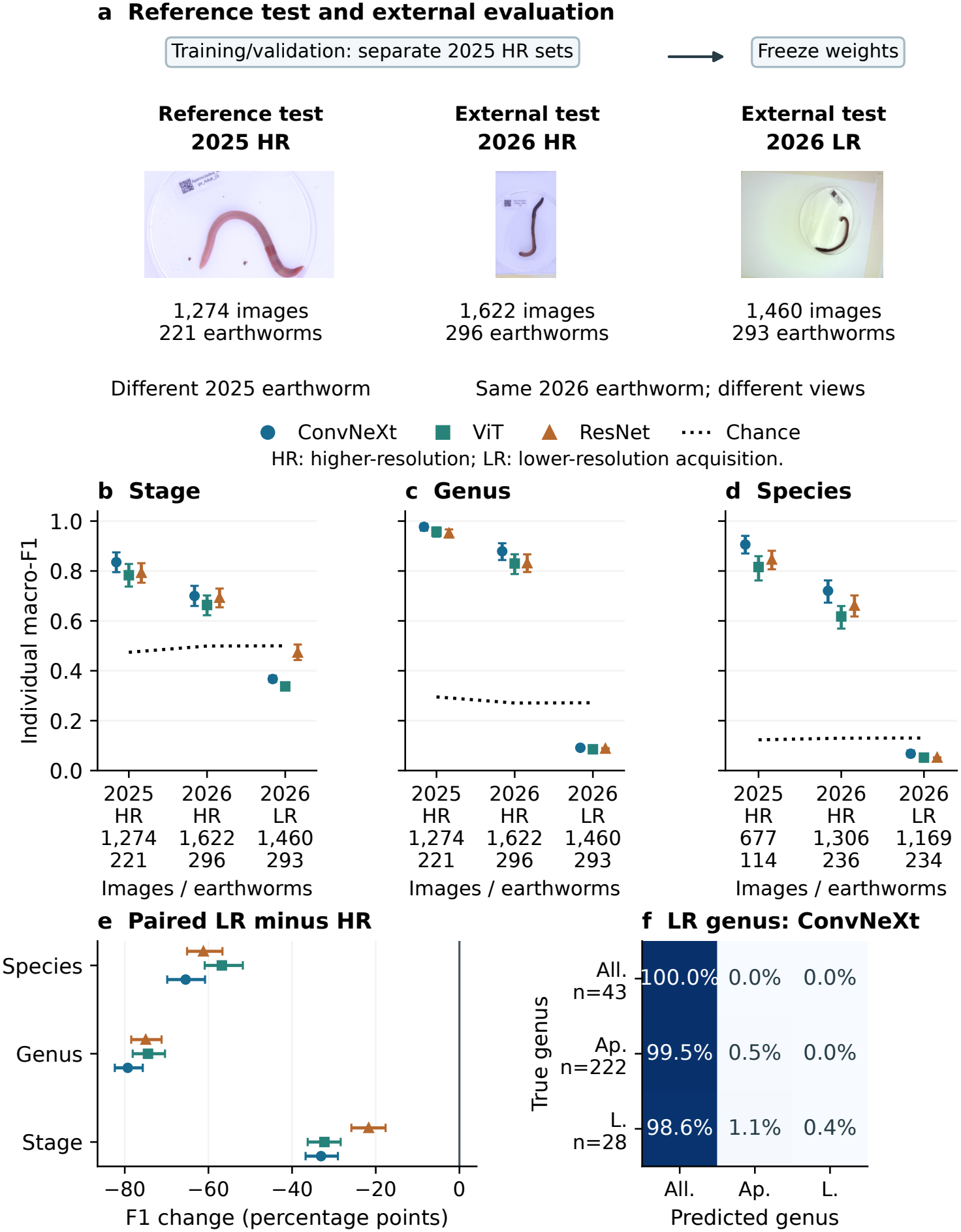
Acquisition-domain comparison. (a) Reference development and frozen external evaluation, illustrated with unsegmented photographs. The 2025 earthworm differs from the paired 2026 HR/LR earthworm; pairing denotes biological identity, not registered poses. (b–d) Stage, genus, and common-six species individual macro-F1 for three architectures; all eight species outputs remain available. Labels give task-specific image/earthworm counts. Means average 30 seeds; error bars are 95% class-stratified earthworm-bootstrap intervals conditional on fitted models. Dotted lines show simulated uniform-prediction F1 using the full output vocabulary and observed evaluation labels (S3). (e) LR minus HR F1 on identical paired earthworms: 293 for stage/genus and 234 for resolved species. Intervals use shared earthworm resamples, averaging seed scores within each. (f) ConvNeXt LR genus confusion matrix, pooling the 30 seeds on those 293 earthworms. Cells provide row-normalised percentages; labels provide true-class earthworm support. Additional class-specific results and native-feature UMAP are provided in Figures S6 and S8, respectively.

The within-individual comparison more directly assessed acquisition-associated differences. For the same 234 resolved species-labelled earthworms photographed with both systems in 2026, the LR-minus-HR macro-F1 difference was *−*65.5 percentage points (95% paired-sampling interval [*−*69.8*, −*60.8]). Across 2025 HR, 2026 HR and 2026 LR, genus F1 was 0.977, 0.879 and 0.091, respectively, while stage F1 was 0.835, 0.700 and 0.367. ViT and ResNet also performed poorly on LR species classification (both 0.052), indicating that the decline was observed across all three tested architectures. LR genus predictions were concentrated almost entirely in *Allolobophora*, as shown in the paired-cohort confusion matrix (Figure 4). Architecture-specific and class-specific results are provided in Table S3 and Figure S6, respectively, with a descriptive native-feature UMAP in Figure S8.

#### Calibration performance and feature alignment

Cross-validated LR-to-HR calibration improved LR classification without updating the pretrained encoder or the original classification heads for the geometric methods (Table 2; Figure 5). Relative to uncorrected LR species F1 of 0.067, CORAL increased F1 to 0.310, a paired improvement of 24.3 percentage points (95% sampling interval [20.9, 27.7]). Paired ridge increased species F1 to 0.343, an improvement of 27.5 points ([24.7, 30.1]). Mean shift and Procrustes achieved species F1 scores of 0.188 and 0.272, respectively. The supervised head-ridge comparator reached 0.369, but additionally required taxonomic labels for calibration earthworms and replaced the prediction heads; it is therefore not an equal-information comparison. All corrected species scores remained substantially below the 2026 HR score of 0.721. Percentage-point contrasts were calculated before rounding the displayed F1 scores.

**Figure 5:**
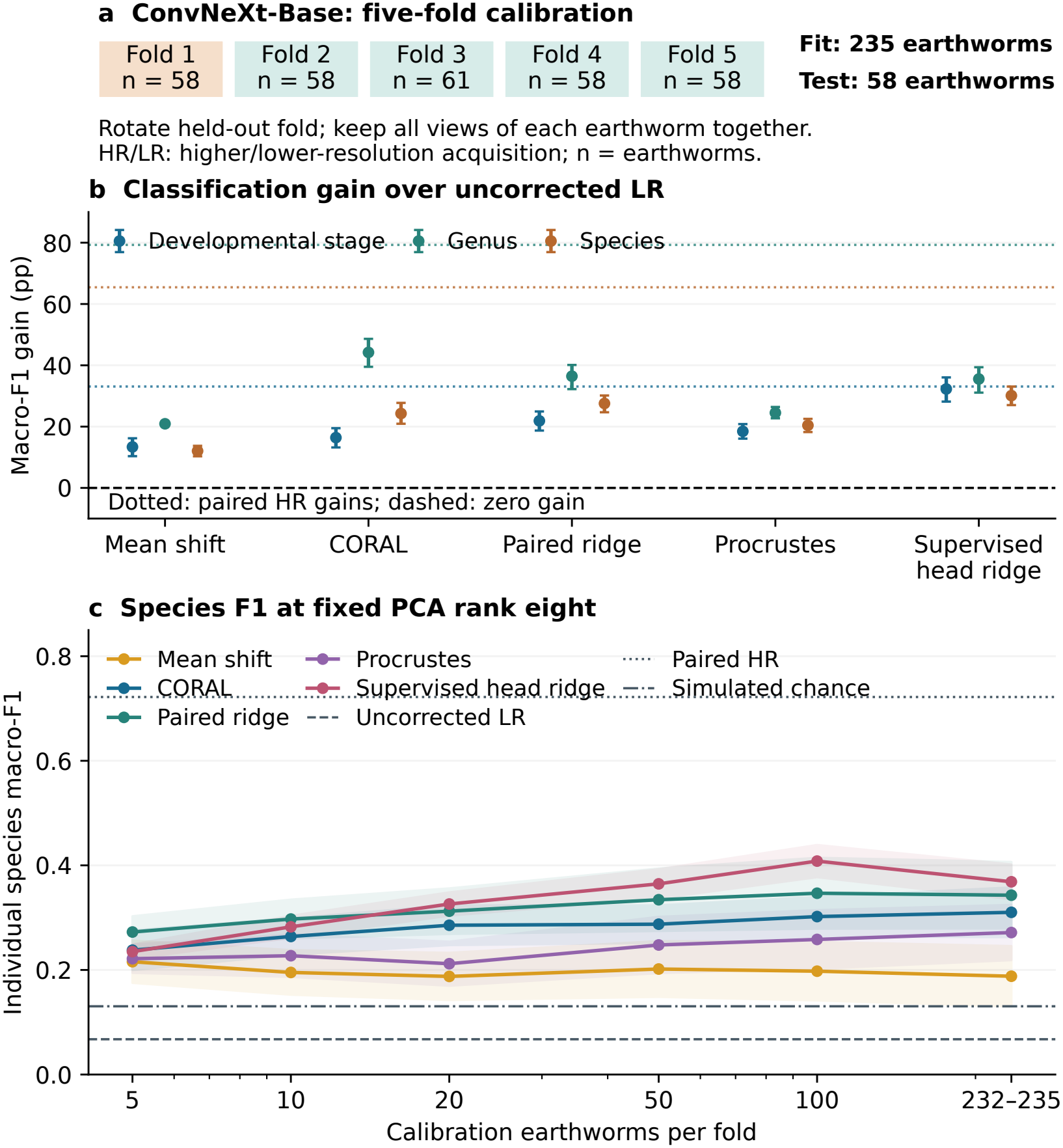
ConvNeXt-Base calibration and sample-efficiency analysis on held-out earthworms. (a) Five-fold rotation with all views and both cameras retained within each earthworm. Four folds fit/test on 235/58 earthworms; one uses 232/61. Each earthworm is tested once per seed. (b) Individual macro-F1 gains over uncorrected LR, with 95% paired, class-stratified earthworm-bootstrap intervals for the 30-seed mean. Dotted coloured references indicate the corresponding unmodified HR gain for the same paired earthworms. (c) Common-six species F1 using 5–100 calibration earthworms per fold and the complete complementary folds (232–235 earthworms; plotted at their approximate midpoint). PCA rank remains eight; basis and maps are refitted. Three nested group-balanced repeats are averaged within seed; shading is one seed standard deviation. Dashed, dotted, and dash–dot references denote uncorrected LR, paired HR, and simulated chance. Geometric mappings retain the original heads; supervised head replacement additionally requires calibration labels.

**Table 2:** ConvNeXt-Base global LR-to-HR calibration on five folds containing different earthworms. Values are the mean individual macro-F1 over 30 seeds, pooling 293 stage/genus earthworms and 234 resolved-species earthworms. Brackets give 95% earthworm-bootstrap intervals for species F1, conditional on fitted models/maps. All PCA-based fits use rank eight. Bold marks the highest task mean; methods differ in required information. The supervised head comparator also uses the shared-camera basis.

| Method | Stage | Genus | Species [95% interval] | Calibration inputs |
|---|---|---|---|---|
| Uncorrected | 0.367 | 0.091 | 0.067 [0.057, 0.080] | None |
| Mean shift | 0.501 | 0.301 | 0.188 [0.171, 0.204] | Features from both streams |
| CORAL | 0.531 | **0.533** | 0.310 [0.270, 0.349] | Features from both streams |
| Paired ridge | 0.586 | 0.456 | 0.343 [0.309, 0.374] | Features and matching earthworm IDs |
| Procrustes | 0.551 | 0.336 | 0.272 [0.245, 0.297] | Features and matching earthworm IDs |
| Head ridge | **0.690** | 0.447 | **0.369** [0.339, 0.395] | Both-camera features and labels |

Feature-space correspondence did not predict the ranking of classification outcomes. The mean same-earthworm cosine distance was 0.870 before correction, 0.516 after CORAL, 0.392 after paired ridge and 0.491 after mean shift. Despite its smaller paired-feature distance, ridge yielded lower genus F1 than CORAL (0.456 versus 0.533), although ridge yielded higher species F1 (0.343 versus 0.310). Thus, stronger alignment in this geometric measure did not consistently correspond to greater task-level recovery. Descriptive probability-space projections are provided in Figure S5.

Class-specific outcomes also differed among donor calibration sets. A mapping fitted using other paired *Ap. longa* individuals yielded mixed-cohort class F1 of 0.509 for *Ap. longa* but 0.000 for *All. chlorotica*. A mapping fitted using *All. chlorotica* instead yielded F1 of 0.365 for that species and 0.370 for *Ap. longa*. These scores include false positives from all held-out eligible groups. Since donor composition and sample size varied together, the contrasts cannot isolate the effect of donor taxon alone. The donor-specific contrasts and calibration-group support are presented in Figure S2 and Table S7; the evaluation populations are described in Supporting Information S5.

#### Calibration sample size and transformation rank

Under the fixed rank-eight analysis, paired-ridge species F1 increased from 0.273 with five calibration earthworms to 0.297 with ten, 0.312 with 20, 0.334 with 50 and 0.347 with 100. Using the full complementary calibration folds (232–235 earthworms) yielded 0.343, so the observed trajectory was not strictly monotonic. CORAL species F1 increased from 0.238 with five calibration earthworms to 0.302 with 100 and 0.310 with the full folds. When the earlier adaptive-rank ridge analysis was rescored on the same individuals and categories, its full-fold species F1 was 0.458, compared with 0.343 at fixed rank eight. The 11.5-percentage-point difference indicates sensitivity to transformation capacity. Neither design isolates the effect of sample number (Supporting Information S6; Table S4; Figure S3).

## 4 Discussion

This study advances automated earthworm identification by demonstrating that standardised photographs can support accurate classification of genus, multiple species and developmental stage. ConvNeXt achieved individual-level macro-F1 scores of 0.977 for genus, 0.906 for the six shared species categories and 0.835 for adult–juvenile classification. The retention of substantial species-level performance (0.721) on independently collected specimens photographed using the reference workflow further demonstrates that useful discrimination extends beyond the individuals used for model development. For a group whose morphological identification remains particularly challenging, these results demonstrate the feasibility of automated specimen identification. Our controlled experiments establish how visual information, biological training coverage and acquisition compatibility affect classifier performance, and how calibration can partially recover it.

### Multispecies and developmental-stage identification

Previous studies established the feasibility of earthworm identification from images but addressed more restricted questions. Andleeb et al. (2021) distinguished *Eisenia fetida* from other earthworms in a binary task, while Malewski et al. (2025) used scanner-derived textures to distinguish three taxonomic groups representing different genera. The British Earthworm Image Recognition Project assembled a broader, 21-species reference collection but reported limited initial image-level performance (Brown, 2024). Differences in taxonomic composition, acquisition and evaluation metrics preclude a direct ranking of classifiers. Our advance is to demonstrate strong genus- and multispecies-level recognition alongside developmental-stage prediction within the same specimen-linked study, and to investigate the constraints on each task experimentally.

Developmental-stage recognition is particularly relevant to earthworm identification. Morphological identification of lumbricids commonly relies on sexually mature characters that juveniles lack (Richard et al., 2010; Jänsch et al., 2025). Predicting genus, species and developmental stage simultaneously offers a basis for specimen triage and retention of informative coarser biological records when species identification is unresolved. Hierarchical classification can preserve higher-rank information in other invertebrate-imaging applications (Bjerge et al., 2023). We did not enforce hierarchical consistency between heads or calibrate predictive confidence; species-level evaluation excludes unresolved reference labels. The achievement is therefore automated prediction of expert-assigned taxonomic and developmental-stage labels, not a replacement for specialist or molecular assessment of every juvenile or cryptic lineage.

### Which visual information is useful?

Our visual-information experiments move beyond evaluating an unchanged classifier by testing what can be learned from systematically altered representations. When ConvNeXt was retrained on greyscale photographs, eight-category species macro-F1 remained 0.833, compared with 0.820 using colour. Although this contrast establishes neither greyscale superiority nor equivalence, it demonstrates that substantial species information remains accessible without chromatic cues. Colour improved genus and developmental-stage recognition, whereas silhouettes were less informative across all tasks. The performance retained after downsampling and patch permutation further suggests that discriminatory information is distributed across several kinds of visual structure. These findings show why imaging and preprocessing requirements should be evaluated in relation to the biological prediction task (Ärje et al., 2020; East et al., 2025).

The experiments do not identify the anatomical characters used by the network. Transformations affect overlapping visual properties, and patch permutations preserve local detail while introducing artificial boundaries. Because each model was retrained, the results establish information sufficiency under specified representations rather than tolerance of unexpected degradation by a fixed classifier. All classifiers used 224 *×* 224-pixel inputs; whether retaining more of the native image resolution improves discrimination of fine morphological characters remains an important question for future work.

### Biological coverage matters beyond image number

Our count-matched removal experiments distinguish the effects of biological representation from those of training-set size. Removing a species–developmental-stage group ordinarily reduces both biological coverage and the number of training examples. Our count-matched removal design distinguishes these effects by controlling both specimen and image counts while selectively withholding a biological group. Removing 84 juvenile *Aporrectodea longa* individuals (455 images) reduced focal-species F1 to 0.660, compared with 0.884 after matched random removal retaining both developmental stages. The additional 22.4-percentage-point loss provides direct experimental evidence, relative to these controls, that missing juvenile representation can have consequences beyond reducing the amount of training data.

This distinction informs sampling decisions in biodiversity monitoring: collecting more examples of well-represented groups may not compensate for missing biological variation. Targeted sampling of underrepresented developmental stages, or analogous biological groups such as sexes or seasonal morphs in other taxa, may therefore be more informative than increasing dataset volume alone. Effects were heterogeneous, however; the juvenile *Allolobophora chlorotica* contrast was smaller, and excluding adult *Ap. longa* did not produce a comparable additional loss. Our results support explicit diagnosis of coverage gaps rather than universal sampling thresholds. The three fixed random subsets capture limited variation in training composition, and withheld groups remained present in validation data. These experiments address missing gradient-based training coverage, not complete absence from model development.

### From reference performance to acquisition transfer

The acquisition experiments reveal a major challenge for automated biodiversity identification: strong performance within a standardised workflow does not ensure transfer to another workflow. Species macro-F1 remained 0.721 in 2026 using the reference HR system, yet the same 2026 species-labelled individuals exhibited a 65.5-percentage-point decline in macro-F1 under LR acquisition. Genus and developmental-stage predictions also deteriorated, and the decline was observed across all three tested architectures. This sensitivity is consistent with transfer challenges in camera-trap and bulk-invertebrate image classification (Beery et al., 2018; Norman et al., 2023; Tabak et al., 2020; Fujisawa et al., 2023). Our specimen-paired design enables a direct comparison because individual biological identity is held constant, unlike conventional cross-dataset comparisons.

The cross-campaign HR comparison also changes specimens and exposure settings, while the paired HR–LR comparison changes optics, illumination, viewing geometry and working distance together. The results therefore establish the magnitude of acquisition-workflow differences, not the causal contribution of camera resolution or another individual component. Segmentation and cropping were intended to reduce irrelevant background and standardise framing (Svenning et al., 2026), but do not eliminate acquisition-associated differences. Documenting complete imaging workflows is consequently important for classifier reuse and reproducible biodiversity measurements, as also illustrated by the EntoScan platform (Baghooee et al., 2026).

### Can an existing classifier be adapted?

The calibration experiments demonstrate that existing classifiers can be partially adapted to otherwise incompatible acquisition workflows. Without modifying the original ConvNeXt encoder or classification heads, CORAL increased LR species macro-F1 from 0.067 to 0.310 and paired ridge regression increased it to 0.343 on held-out individuals. This partial recovery shows that feature correction can recover some taxonomically informative distinctions. CORAL requires features from both workflows, whereas paired ridge additionally requires individual correspondence. The supervised head-replacement comparator achieved 0.369 but requires taxonomic labels and replaces the original heads, so it is not an equal-information comparison.

Our results also expose a limitation of relying on geometric alignment alone: paired ridge produced closer same-individual features than CORAL but lower genus F1, despite higher species F1. Donor-specific mappings could benefit one species while harming another, consistent with the potential loss of biologically informative distinctions during alignment (Zhao et al., 2019). Partial recovery was possible with small calibration sets, but biological composition and transformation capacity influence the outcome; rank eight is not necessarily optimal. Independent taxonomic evaluation is therefore essential. None of the tested fixed-rank corrections restored 2026 HR species performance. Target-domain training is a complementary strategy (Gardiner et al., 2025), but we did not compare feature calibration directly with fine-tuning.

### A reusable resource and a broader evaluation approach

The specimen-linked dataset is a major contribution: 9,273 analysed images of 1,401 distinct earthworms across two campaigns, including 293 individuals represented in both 2026 acquisition streams. Linking repeated views to specimen identity, taxonomic labels and developmental stage allows individual-disjoint evaluation, addressing a known source of optimistic performance estimates (Roberts et al., 2017). Beyond this established principle, the combination of paired acquisitions, biological annotations and fixed experimental partitions enables controlled investigations of visual information, species–stage coverage and acquisition transfer. The openly available dataset, models and software (Mehrotra et al., 2026a,b; Mehrotra, 2026) support methodological research as well as classifier development.

The experimental design connects observed performance losses to specific practical responses: changing imaging protocols, collecting underrepresented specimens or adapting an existing classifier. These questions are relevant wherever developmental or morphological variation and changing imaging conditions complicate automated biodiversity identification. For earthworm research, model-assisted assignment of genus, species and developmental stage could support the processing of standardised collections and prioritisation of expert verification. The framework has not yet been validated in other taxa, and prospective studies are needed to establish whether these approaches reduce workload, cost or identification error.

### Scope and future validation

The findings apply to the evaluated taxa, expert-assigned reference labels and acquisition workflows. The 2025 reference benchmark informed architecture selection; the 2026 cohort tests generalisation to different individuals, not necessarily independent geographical populations (location information is incomplete; Supporting Information S2). Independent test support was especially limited for *Lumbricus castaneus* and *L. festivus*, each represented by one reference test individual (Table S5). Class-stratified resampling cannot estimate between-individual variation for these classes, and repeated training seeds do not replace biological replication. The uncertainty intervals condition on the observed cohort, fitted models and calibration maps rather than independent deployments. Future validation should extend geographical and taxonomic coverage, test higher-resolution inputs and alternative adaptation approaches, and assess operational identification in conjunction with expert review.

Standardised photographs support automated genus, species and developmental-stage identification of earthworms, but reliability depends on the visual information captured, the biological groups represented during training and the acquisition workflow. By integrating multispecies and developmental-stage classification with controlled visual-information experiments, count-matched biological exclusions and specimen-paired acquisition comparisons, we establish a biologically informed experimental approach to evaluating classifier reliability. Alongside the openly available specimen-linked dataset, trained models and reproducible software, the experimental design supports further development of automated earthworm identification and comparable investigations in other biodiversity-imaging applications.

