## Supplementary Information for "Getting the whole earthworm picture: biologically informed evaluation of image classification"

This supplement documents the experimental conditions, evaluation populations and sensitivity analyses supporting the main manuscript. HR and LR denote the higher- and lower-resolution acquisition workflows, respectively; Canon and USB are their corresponding identifiers in the original figures and data files. References cited in this supplement are listed in the main manuscript.

### S1. Experimental design and reproducibility

The analyses distinguish three sources of variation: visual information, biological training coverage and acquisition compatibility. Table S1 summarises the controls underlying each comparison. These procedures were evaluated on earthworms; their performance in other organismal groups remains untested. The reference partitions contain 718 training, 166 validation and 221 test earthworms, with all photographs of an individual confined to one partition. The calibration manifest assigns 293 paired individuals to five folds, maintaining separation between calibration and evaluation specimens. Saved predictions and feature vectors permit evaluation independently of neural-network training. The numerical summaries, configuration records and manifests document the scoring populations and output-label maps.

Table S1: Experimental comparisons, controls and their interpretation. The individual earthworm is the biological unit of evaluation.

| Comparison | Control | Interpretation |
| --- | --- | --- |
| Reference classification | Specimen-disjoint partitions; common label maps | Internal benchmark and architecture comparison |
| Visual information | Retrain and evaluate each representation; fixed test individuals | Information sufficient for learning the task |
| Biological coverage | Within-species removals matched for individuals and images; fixed class weights, outputs and evaluation cohorts | Additional loss associated with missing species–stage coverage |
| Acquisition transfer | Common scoring labels; same individuals in paired 2026 comparison | Sensitivity to changes in acquisition workflow |
| Feature calibration | Held-out individuals; frozen encoder; fixed original heads for geometric methods | Recovery of task performance after adaptation |
| Calibration composition and size | Fixed outer folds; donor-specific or nested group-balanced calibration sets | Sensitivity to biological composition and calibration budget |

### S2. Acquisition and preprocessing

Earthworms were collected and identified by taxonomic experts before imaging. Recorded timestamps refer to image acquisition rather than field collection. Collection-location codes are available for 2026 but not for 2025; they do not constitute a complete collection register. The imaging records do not document the taxonomic key, detailed diagnostic criteria, specimen-handling protocol or voucher accessions. Reference labels therefore represent expert-assigned identifications rather than independently verified molecular species identities.

The HR workflow used a Canon EOS R7 with a Laowa 100 mm f/2.8 2× Ultra Macro APO lens (Canon RF mount), in a white-background PULUZ light box. The same body, lens and reported lighting setting were used in both campaigns. Raw-file EXIF records verify image dimensions, ISO and exposure time. The LR workflow used an SVPRO 8-MP UVC USB 2.0 webcam with a 2.8–12 mm variable-focal-length macro lens. The workflows differed in optics, illumination, geometry and working distance (Table S2; main Figure 1B). The comparison thus concerns the combined acquisition workflow rather than a single physical camera property.

Table S2: Acquisition equipment and recorded settings. Unrecorded settings are distinguished from documented specifications.

| Property | 2025 HR | 2026 HR | 2026 LR |
| --- | --- | --- | --- |
| Camera | Canon EOS R7 | Same Canon EOS R7 | SVPRO 8-MP UVC USB 2.0 |
| Native pixels | $6960 \times 3904$ | $6960 \times 3904$ | $3264 \times 2448$ |
| ISO; exposure | 400; 1/320 s | 400; 1/60 s | Not recorded |
| Capture control | Not established | gPhoto2 | OpenCV; eight warm-up frames |
| Lens | Laowa 100 mm f/2.8 2× Ultra Macro APO | Same lens | 2.8–12 mm; selected zoom unrecorded |
| Capture aperture | Not recorded | Not recorded | Not recorded |
| Light box | PULUZ 16×16 inch; 480 LEDs; 80% dimmer | Same reported setting | PULUZ Type-C 40×40 cm; warm/cool lights at maximum |
| Background | White | White | White |
| View; distance | Overhead; approx. 40 cm | Overhead; approx. 40 cm | Oblique; approx. 20 cm |
| Mount geometry; diffusion | Not recorded | Not recorded | Not recorded |

The 2026 Python/Flask capture interface validates specimen and location barcodes and mass, and supports single-image or five-image burst capture, preview, discard and confirmation. gPhoto2 controls HR acquisition and OpenCV controls LR acquisition. Per-image CSV metadata record specimen and location identifiers, camera, session, sequence, timestamp, relative path, byte size and checksum. The application requirements specify Flask 3.1.1, Python gphoto2 2.6.4

and OpenCV 4.12.0.88; these pins document intended dependencies, not verified capture-time versions. The 2025 control software is not established from the application records. Camera-test images are stored separately from specimen photographs.

The common preprocessing pipeline generates an earthworm mask with a custom-trained YOLOv8 model, retains the largest connected foreground component, extracts an orientation-aligned padded square crop and resizes it to $224 \times 224$ pixels. Retained crops were visually inspected. Evaluation is conditional on the retained images: 6,191 images from 1,105 individuals (2025 HR), 1,622 from 296 (2026 HR) and 1,460 from 293 (2026 LR). Three of the 296 photographed individuals are not represented among the retained LR images. Paired comparisons are restricted to the 293 individuals represented in both 2026 streams; species-level paired evaluation includes 234 individuals with resolved labels. The complete 2026 HR species-labelled cohort contains 236 individuals. Figure S1 illustrates the implemented input path using saved raw images, crops and classifier inputs. These examples check decoding, scaling, resizing and normalisation, rather than providing a quantitative assessment of mask accuracy.

#### S3. Classification metrics and uncertainty

All architecture comparisons use the same specimen partitions and label maps. The 2025 test benchmark informed the selection of ConvNeXt; the validation-loss ranking independently supports this choice, but the benchmark is not a fully untouched post-selection test. External data were not used to select the architecture or representative seed.

The primary acquisition comparison scores the six species categories represented in all streams, while retaining all eight classifier outputs. Predictions outside the six scored categories count as errors. The secondary fixed-eight analysis includes all eight labels in the macro-average, assigning zero F1 to absent classes when the score is undefined. Genus and developmental stage use their full vocabularies. The eight-category visual-information benchmark and six-category acquisition benchmark have different scoring populations and should not be compared as identical tasks. Table S3 and Figure S6 report architecture- and class-specific outcomes.

Individual decisions use majority vote for the visual experiments and mean probabilities for the primary acquisition, calibration and matched-removal experiments. Image-level scores and alternative view aggregation are secondary analyses (S7). Class-stratified bootstrap intervals use 2,000 specimen resamples and condition on the fitted models and observed cohort; paired comparisons use identical resampled individuals. In the crossed sensitivity analysis, model seeds were also resampled. Seed standard deviations describe training variability rather than biological replication. Calibration maps are held fixed in the bootstrap. The simulated uniform-prediction reference uses 10,000 draws from the complete output vocabulary scored on the actual evaluation population, rather than assuming chance F1 equals $1/K$.

Table S3: Individual macro-F1 by architecture and acquisition. Values are means across 30 seeds with 95% specimen-bootstrap intervals conditional on the fitted models. Species scores use the six shared categories.

| Acquisition | Architecture | Stage | Genus | Species |
| --- | --- | --- | --- | --- |
| 2025 HR | ConvNeXt | .835 [.795,.875] | .977 [.962,.989] | .906 [.870,.941] |
| 2025 HR | ViT-B/16 | .783 [.737,.828] | .957 [.938,.974] | .816 [.762,.859] |
| 2025 HR | ResNet-50 | .793 [.753,.831] | .951 [.934,.967] | .846 [.807,.881] |
| 2026 HR | ConvNeXt | .700 [.660,.740] | .879 [.844,.911] | .721 [.673,.762] |
| 2026 HR | ViT-B/16 | .664 [.623,.702] | .830 [.788,.867] | .618 [.569,.659] |
| 2026 HR | ResNet-50 | .693 [.654,.730] | .831 [.796,.867] | .661 [.618,.702] |
| 2026 LR | ConvNeXt | .367 [.355,.380] | .091 [.088,.095] | .067 [.057,.080] |
| 2026 LR | ViT-B/16 | .337 [.332,.343] | .085 [.085,.085] | .052 [.052,.052] |
| 2026 LR | ResNet-50 | .473 [.443,.505] | .088 [.086,.090] | .052 [.052,.053] |

### S4. Visual-information and biological-coverage experiments

#### Multitask loss and training configuration

To account for class imbalance, we calculated inverse-frequency weights from the number of *distinct training earthworms* carrying a label for each task, rather than from the number of images. Let $n_{tc}$ denote this count for class $c$ in task $t$, and let $K_t$ be the number of output classes. We normalised the weights to have mean one within each task:

$$u_{tc} = \frac{1}{\max(n_{tc}, 1)}, \qquad w_{tc} = \frac{u_{tc}}{K_t^{-1} \sum_{c'=1}^{K_t} u_{tc'}}. \tag{S1}$$

For an image batch, $B_t$ contains only images with a recorded label for task $t$. We calculated a weighted cross-entropy for each available task and combined the losses as

$$\ell_t = -\frac{\sum_{j \in B_t} w_{t,y_{jt}} \log p_t(y_{jt} \mid x_j)}{\sum_{j \in B_t} w_{t,y_{jt}}}, \qquad \mathcal{L} = \frac{\sum_{t \in A} \lambda_t \ell_t}{\sum_{t \in A} \lambda_t}, \tag{S2}$$

where $A = \{t : |B_t| > 0\}$ and the task weights for genus, species and developmental stage were 1.0, 0.5 and 2.0, respectively. Images without a resolved species label contributed to the genus and stage losses but not to the species loss. When a batch contained no resolved species labels, that task was omitted and the normalising denominator decreased from 3.5 to 3.0. Although class weights were calculated from individual counts, the losses were evaluated over images; earthworms with more usable views could therefore contribute more frequently to optimisation.

Training was conducted on GenomeDK using AdamW, a learning rate of $3 \times 10^{-4}$, weight decay of $10^{-4}$, batch size of 256 and a maximum of 200 epochs. Horizontal and vertical flips were each applied with probability 0.5, and random rotation was configured with a magnitude of $270^\circ$. We evaluated validation loss every five epochs and retained the checkpoint with the lowest observed validation loss. For each architecture, 30 runs used seeds $40, 140, \ldots, 2940$ on the same individual-level data split.

#### Visual representations

Each transformation is applied to training and evaluation images, and a model is fitted separately for each representation. The stored visual-condition outputs contain hard predictions; majority voting yields one decision per specimen. The unmodified visual condition has its own repeated training runs, so its result need not equal the reference architecture benchmark. The combined-transform experiment uses 50% and 75% blur; its zero-blur controls come from the standalone conditions. Example images illustrate the recorded transformations and are not estimates of the anatomical features used by the network. Task-specific scores are reported separately for genus, stage and eight-category species classification.

A binary silhouette was obtained by thresholding the segmented image at $5/255$. Greyscale images were formed by converting the image to luminance and replicating that channel three times. Gaussian blur used a standard deviation of $\sigma = 64p/100$ pixels at configured severity $p$; blur is distinct from resolution reduction. Downsampling retained $\max\{1, \mathrm{round}[224(1 - p/100)]\}$ pixels along each axis before bilinear restoration to $224 \times 224$ pixels. Patch shuffling used seeded permutations of grids containing $2 \times 2$, $4 \times 4$, $8 \times 8$ or $16 \times 16$ patches.

For combined transformations, we first blurred the complete RGB image and then either converted it to greyscale or divided it into a $16 \times 16$ grid of $14 \times 14$-pixel patches. For the latter condition, a fixed, seeded permutation rearranged all 256 blurred patches while retaining the pixels within each patch; no unblurred content was restored. The main figure shows the saved 50% and 75% combined-blur conditions. Zero-blur values are from the corresponding standalone controls, not separately trained combined conditions (main Figure 2).

#### Matched-removal design

The primary biological-coverage experiment comprises 25 conditions: one full-data reference, six species–stage exclusions and three matched random-removal subsets for each exclusion. Each condition is fitted with 30 seeds (750 fits). All use batch size 16, including the corresponding full-data reference; the batch-256 architecture benchmark is not used for these contrasts. Validation and test specimens, class weights and output vocabularies remain unchanged. Validation contains examples of the excluded stage, so the intervention concerns gradient-based training coverage, not complete absence during development.

Removed adult and juvenile groups contain, respectively, 38 and 76 individuals (216 and 421 images) for *Allolobophora chlorotica*; 22 and 84 (133 and 455 images) for *Aporrectodea longa*; and 18 and 15 (96 and 82 images) for *Ap. rosea*. For each subset seed (2026, 2027 and 2028), 2,000 candidate sets of the required number of individuals are sampled without replacement within the focal species. All views of selected individuals are removed. Candidates leaving no representatives of either developmental stage are rejected. The first valid candidate achieving the smallest absolute discrepancy in image count is retained; all 18 selected subsets match both individual and image counts exactly. The subsets are fixed across neural-network seeds. Selection is therefore conditioned on matching image counts rather than uniform over all feasible subsets.

Class weights are calculated once from unique labelled training specimens and held fixed. The available configuration records and weighting implementation were checked for all 750 fits; 33 saved weight records were available for direct verification. Complete saved predictions were checked for cohort coverage, label maps, probability-vector integrity and metric agreement. This verifies the evaluated predictions and configuration consistency, not every checkpoint or saved weight file.

For each focal class, F1 is calculated one-versus-rest on the eligible test cohort, or on all eligible test individuals of the specified stage. Other eligible taxa remain potential false positives. Genus positives include congeneric resolved and unresolved specimens, whereas species positives include only the focal resolved taxon. Table S6 reports absolute F1 and the additional loss relative to the matched controls. The three random-removal scores are averaged within seed, then contrasted with the targeted removal. Bootstrap resampling uses 2,000 taxon–stage-stratified draws of whole individuals shared across conditions and seeds. The intervals condition on the fitted models and three fixed removal subsets.

#### Earlier development-set exclusions

An additional exploratory experiment removed groups from both training and validation, changing the development-set size, class balance and estimated loss weights simultaneously. These batch-256 results (Figure S7) are retained as descriptive sensitivity analyses, not as estimates of the isolated effect of missing training coverage. If removing a species’ sole resolved stage also removes its output, species-level F1 is not estimable. The analytic uniform-prediction class reference is $2n_k/(N + Kn_k)$, where $n_k$ is class support, $N$ is the eligible cohort size and $K$ is the number of outputs. This is an expected-count reference, not a confidence interval.

### S5. Calibration algorithms and evaluation populations

Geometric calibration uses a frozen encoder and original classification heads. Each individual contributes one centroid per acquisition stream. Camera means, the shared PCA basis and scaling are fitted exclusively on calibration specimens. The geometric transformations are defined below. CORAL uses shrinkage covariance estimates without requiring one-to-one identity correspondence; ridge and Procrustes require paired identities. The geometric mapping combines a global mean shift with a PCA-subspace transformation that retains the centred orthogonal residual, and an identity mapping in that subspace reduces exactly to mean shift.

#### Mathematical definitions

For acquisition stream $c$ and individual $i$, the centroid is

$$\bar{\mathbf{z}}_i^c = \frac{1}{m_{ic}} \sum_j f_\theta(x_{icj}), \qquad c \in \{U, C\}, \tag{S3}$$

where $U$ denotes LR and $C$ denotes HR. The geometric methods are fitted to calibration centroids and applied to held-out image features.

For a calibration set comprising $n$ earthworms, let $S$ and $H$ denote matrices of paired LR and HR individual centroids, with column means $a$ and $b$. We fitted one orthonormal PCA basis $P$ to the concatenated, separately centred calibration matrices $[S - a; H - b]$, without using held-out individuals. The primary calibration analysis fixed the PCA rank at $r = 8$, the largest rank supported by the smallest calibration subset ($n = 5$), since $r \leq \min(d, 2n - 2)$. Rank and regularisation were specified in the frozen analysis configuration and not selected using held-out outer-fold F1. With $s$ denoting the root-mean-square magnitude of the LR projections, floored at $10^{-8}$, we defined

$$X = (S - a)P/s, \qquad Y = (H - b)P/s. \tag{S4}$$

We evaluated correlation alignment (CORAL), which matches the second-order feature statistics of the two acquisitions without requiring taxonomic labels or one-to-one row correspondence (Sun et al., 2016). Paired ridge regression uses the known correspondence between each individual's LR and HR centroids (Hoerl and Kennard, 1970). CORAL used Ledoit–Wolf shrinkage covariance estimates (Ledoit and Wolf, 2004). Our paired ridge implementation penalised departure from the identity mapping:

$$A_{\mathrm{CORAL}} = \widehat{C}_X^{-1/2} \widehat{C}_Y^{1/2}, \tag{S5}$$

$$\begin{aligned}
A_{\mathrm{ridge}} &= \arg\min_A \left\{ \|XA - Y\|_F^2 + \lambda n \|A - I_r\|_F^2 \right\} \\
&= I_r + (X^\top X + \lambda n I_r)^{-1} X^\top (Y - X), \qquad \lambda = 0.1.
\end{aligned} \tag{S6}$$

Covariance eigenvalues were floored at $\max\{10^{-6}\,\mathrm{tr}(\widehat{C})/r, 10^{-10}\}$ before matrix square-root calculations. For either fitted matrix $A$, we transformed each held-out *image-level* feature vector $\mathbf{z}$ as

$$T_A(\mathbf{z}) = (\mathbf{z} - a) + [(\mathbf{z} - a)P(A - I_r)]P^\top + b. \tag{S7}$$

This adds a global mean shift and changes the component in the fitted PCA subspace while preserving the orthogonal residual of the centred features. The common scale $s$ cancels in the mapping. Setting $A = I_r$ produces the mean-shift comparator, $T(\mathbf{z}) = \mathbf{z} - a + b$, without truncating the original features.

We also evaluated orthogonal Procrustes as a geometric comparator. It fitted $A = UV^\top$ from the singular-value decomposition $X^\top Y = U\Sigma V^\top$, permitting rotation and reflection but not scaling (Schönemann, 1966). As a supervised comparator, we replaced each original classification head with a multi-output ridge regression head fitted to full-vocabulary one-hot labels from the rank-eight LR coordinates (penalty 1.0, fitted intercept). The encoder remained frozen. Each calibration earthworm contributed equal weight; individuals lacking resolved species labels were omitted only when fitting the species head. Because the coordinates came from the shared-camera PCA basis, this comparator required calibration features from both cameras as well as taxonomic labels for LR calibration earthworms. Its outputs were softmax-transformed before image-probability aggregation. Unlike geometric corrections, head replacement does not yield a corrected-feature distance.

##### Evaluation populations

The supervised ridge comparator replaces the original heads using labelled calibration individuals, while retaining the frozen encoder. Because the PCA basis uses both streams, it is not a target-label-only approach. Classes absent from the calibration labels have zero target columns and consequently zero fitted coefficients and intercepts for those columns. Such a head has no learned discrimination for the omitted class; its performance must not be interpreted as evidence about the encoder's ability to represent that class. No feature-space distance is assigned to head replacement.

Each individual is evaluated once across five outer folds; held-out decisions are pooled before F1 calculation. Donor-specific mappings are applied to all eligible held-out taxa, retaining false positives (Figure S2; Table S7). Within-species calibration uses different individuals from the same species; species-excluded calibration omits the focal group from fitting the mapping, not necessarily from original classifier training. In a restricted single-true-class cohort, $FP_k = 0$ by construction and target-class F1 equals $2q/(1+q)$ for correct fraction $q$. Such diagnostics cannot measure precision against other taxa and are distinct from mixed-cohort class F1.

#### S6. Calibration sample size, mapping capacity and alignment

Nested group-balanced calibration subsets maintain the same evaluation folds. Three draws per size are averaged within each seed, and the full complementary fold is evaluated once. The fixed rank of eight is the largest supported by the five-individual calibration subset; it allows comparison across sizes without increasing the retained dimensionality. The PCA basis and map are refitted for each subset. Five individuals cannot represent all eight biological groups, so sample-size contrasts also reflect changing biological coverage.

The adaptive-rank sensitivity analysis uses $r = \min(32, d, 2n-2)$ and the same scoring labels and pooled folds (Figure S3). With complete calibration folds, paired-ridge common-species F1 is 0.458 under adaptive rank and 0.343 under fixed rank. This contrast indicates sensitivity to mapping capacity, not a pure sample-size effect. Table S4 reports the fixed-rank results.

Table S4: Fixed-rank (eight) common-species individual macro-F1 by calibration-set size. Values average 30 seeds after averaging the three subset repetitions within seed.

| Calibration individuals per fold | CORAL | Paired ridge |
|---|---|---|
| 5 | 0.238 | 0.273 |
| 10 | 0.264 | 0.297 |
| 20 | 0.285 | 0.312 |
| 50 | 0.287 | 0.334 |
| 100 | 0.302 | 0.347 |
| 232–235 | 0.310 | 0.343 |

Mean paired cosine distances in the original feature space are 0.870 before correction, 0.491 after mean shift, 0.516 after CORAL and 0.392 after paired ridge. The ranking of task performance differs from the ranking of geometric alignment. The UMAP displays in Figures S5 and S8 are descriptive visualisations of probability vectors and native features, respectively, not quantitative measures of transfer or alignment. Bootstrap intervals condition on the fitted maps; they do not include uncertainty from refitting maps on new calibration samples. Equal-size donor contrasts and a target-only supervised comparator have not been evaluated.

#### S7. Image-level and multi-view sensitivity

Image-level F1 weights individuals with more views more heavily, so individual-level F1 is the primary endpoint. The secondary inference-view experiment compares majority voting, mean probabilities and mean logits as the requested number of images increases (Figure S4). Where fewer distinct views exist, the recorded sampling procedure reuses photographs. This changes the aggregation procedure without adding independent observations or morphological information. The original scoring definitions are retained and differ from the primary common-six acquisition comparison. The dotted references in this figure use nominal $1/K$, not simulated cohort-specific chance F1. This experiment is an aggregation-sensitivity analysis rather than a test of how many newly acquired views are required.

#### S8. Taxonomic support and detailed results

Table S5 documents the individuals and images contributing to each partition and stream. Of 221 reference test individuals, 116 have resolved species labels (62 adults and 54 juveniles); 114 belong to the six shared categories. Some classes have very limited independent test support: *Lumbricus castaneus* and *L. festivus* each have only one test individual. Class-stratified resampling cannot estimate between-individual variability within such classes. Species-level evaluation cannot establish identification performance for unresolved juveniles. The *L. terrestris/herculeus* label is an operational category, not a molecular resolution of its constituent taxa.

Table S5: Taxonomic and developmental-stage support. Cells give individuals / images. Unresolved juveniles contribute to genus and stage but not species supervision or evaluation. HR and LR columns overlap biologically in 2026.

| Taxonomic category | Stage | 2025 train | 2025 val. | 2025 test | 2026 HR | 2026 LR |
| --- | --- | --- | --- | --- | --- | --- |
| *All. chlorotica* | Adult | 38/216 | 9/47 | 16/99 | 20/105 | 20/101 |
| *All. chlorotica* | Juvenile | 76/421 | 18/101 | 19/108 | 23/122 | 23/110 |
| *Aporrectodea* unresolved | Juvenile | 251/1364 | 65/348 | 72/403 | 43/222 | 42/207 |
| *Ap. caliginosa* | Adult | 24/134 | 2/16 | 10/55 | 21/109 | 21/110 |
| *Ap. longa* | Adult | 22/133 | 2/11 | 4/28 | 38/236 | 38/196 |
| *Ap. longa* | Juvenile | 84/455 | 18/98 | 29/163 | 43/220 | 42/198 |
| *Ap. rosea* | Adult | 18/96 | 5/26 | 3/17 | 30/156 | 30/151 |
| *Ap. rosea* | Juvenile | 15/82 | 5/30 | 6/34 | 22/116 | 21/101 |
| *Ap. tuberculata* | Adult | 67/394 | 14/81 | 24/152 | 28/167 | 28/143 |
| *Lumbricus* unresolved | Juvenile | 109/613 | 23/128 | 33/184 | 17/94 | 17/84 |
| *L. castaneus* | Adult | 1/6 | 2/11 | 1/5 | 0/0 | 0/0 |
| *L. festivus* | Adult | 9/51 | 2/10 | 1/5 | 0/0 | 0/0 |
| *L. terrestris/herculeus* | Adult | 4/31 | 1/14 | 3/21 | 11/75 | 11/59 |

Table S6: Matched-removal results. G/S denote genus/species; support is target positives / eligible test individuals. Ref., Stage and Random are mean F1 across 30 seeds for full training, stage removal and matched random removal. Excess is $100(\text{Random} - \text{Stage})$ in percentage points, with 95% paired specimen-bootstrap intervals. The three fixed random subsets are averaged within seed; the intervals condition on fitted models and subsets.

| Group removed | Task | Test stage | Support | Ref. | Stage | Random | Excess (pp) |
| --- | --- | --- | ---: | ---: | ---: | ---: | --- |
| All. chlorotica; adult | G | Both | 35/221 | 0.946 | 0.871 | 0.929 | +5.8 [3.4, 8.8] |
| | G | Omitted | 16/62 | 0.966 | 0.862 | 0.941 | +7.9 [3.9, 14.4] |
| | G | Retained | 19/159 | 0.931 | 0.875 | 0.919 | +4.4 [1.9, 7.9] |
| | S | Both | 35/116 | 0.971 | 0.878 | 0.940 | +6.2 [4.2, 8.8] |
| | S | Omitted | 16/62 | 0.971 | 0.843 | 0.934 | +9.0 [5.6, 14.7] |
| | S | Retained | 19/54 | 0.971 | 0.903 | 0.945 | +4.3 [2.5, 6.8] |
| All. chlorotica; juvenile | G | Both | 35/221 | 0.946 | 0.868 | 0.932 | +6.3 [2.8, 10.4] |
| | G | Omitted | 19/159 | 0.931 | 0.809 | 0.919 | +11.0 [4.7, 19.3] |
| | G | Retained | 16/62 | 0.966 | 0.927 | 0.947 | +2.0 [-1.7, 4.7] |
| | S | Both | 35/116 | 0.971 | 0.871 | 0.939 | +6.8 [3.6, 10.6] |
| | S | Omitted | 19/54 | 0.971 | 0.816 | 0.944 | +12.8 [7.4, 20.8] |
| | S | Retained | 16/62 | 0.971 | 0.926 | 0.933 | +0.7 [-2.7, 3.7] |
| Ap. longa; adult | G | Both | 148/221 | 0.984 | 0.981 | 0.944 | -3.7 [-3.9, -3.5] |
| | G | Omitted | 41/62 | 0.986 | 0.979 | 0.944 | -3.5 [-3.9, -3.2] |
| | G | Retained | 107/159 | 0.982 | 0.982 | 0.944 | -3.8 [-4.0, -3.5] |
| | S | Both | 33/116 | 0.946 | 0.909 | 0.894 | -1.5 [-2.2, -0.6] |
| | S | Omitted | 4/62 | 0.807 | 0.760 | 0.744 | -1.6 [-4.8, 1.1] |
| | S | Retained | 29/54 | 0.965 | 0.928 | 0.916 | -1.2 [-2.0, -0.2] |
| Ap. longa; juvenile | G | Both | 148/221 | 0.984 | 0.924 | 0.954 | +3.0 [2.1, 4.0] |
| | G | Omitted | 107/159 | 0.982 | 0.916 | 0.952 | +3.6 [2.4, 4.8] |
| | G | Retained | 41/62 | 0.986 | 0.944 | 0.960 | +1.6 [0.7, 2.5] |
| | S | Both | 33/116 | 0.946 | 0.660 | 0.884 | +22.4 [13.1, 34.7] |
| | S | Omitted | 29/54 | 0.965 | 0.669 | 0.908 | +23.9 [13.8, 37.3] |
| | S | Retained | 4/62 | 0.807 | 0.599 | 0.686 | +8.7 [-2.7, 30.7] |
| Ap. rosea; adult | G | Both | 148/221 | 0.984 | 0.948 | 0.961 | +1.3 [1.1, 1.6] |

Table S6 (continued)

| Group removed | Task | Test stage | Support | Ref. | Stage | Random | Excess (pp) |
|---|---|---|---:|---:|---:|---:|---|
| | G | Omitted | 41/62 | 0.986 | 0.947 | 0.962 | +1.5 [1.0, 2.1] |
| | G | Retained | 107/159 | 0.982 | 0.948 | 0.961 | +1.3 [0.9, 1.6] |
| | S | Both | 9/116 | 0.968 | 0.882 | 0.911 | +2.9 [-1.5, 8.6] |
| | S | Omitted | 3/62 | 0.957 | 0.853 | 0.876 | +2.2 [-6.1, 23.0] |
| | S | Retained | 6/54 | 0.976 | 0.892 | 0.936 | +4.4 [0.2, 11.2] |
| Ap. rosea; juvenile | G | Both | 148/221 | 0.984 | 0.980 | 0.985 | +0.5 [0.3, 0.7] |
| | G | Omitted | 107/159 | 0.982 | 0.980 | 0.986 | +0.5 [0.3, 0.7] |
| | G | Retained | 41/62 | 0.986 | 0.979 | 0.982 | +0.4 [-0.1, 0.8] |
| | S | Both | 9/116 | 0.968 | 0.934 | 0.945 | +1.2 [-0.1, 2.4] |
| | S | Omitted | 6/54 | 0.976 | 0.962 | 0.965 | +0.4 [-0.9, 1.6] |
| | S | Retained | 3/62 | 0.957 | 0.891 | 0.913 | +2.3 [-0.6, 4.5] |

Table S7: Donor support for the paired-ridge transfer matrix (Figure S2). Each donor-specific map is evaluated on the complete held-out mixed cohort, including 234 resolved species-labelled individuals across folds. Differences among donors reflect both composition and sample size.

| Donor | Calibration individuals/fold | Held-out donor individuals |
|---|---:|---:|
| *All. chlorotica* | 34–35 | 43 |
| *Ap. caliginosa* | 16–17 | 21 |
| *Ap. longa* | 64 | 80 |
| *Ap. rosea* | 40–41 | 51 |
| *Ap. tuberculata* | 22–23 | 28 |
| *L. terrestris/herculeus* | 8–9 | 11 |
| *Ap.* unresolved | 33–34 | 42 |
| *L.* unresolved | 13–14 | 17 |

#### S9. Research resources

The specimen-linked dataset (Mehrotra et al., 2026a), model weights (Mehrotra et al., 2026b) and accompanying software (Mehrotra, 2026) are publicly available on Zenodo. The weight archive contains the trained segmentation model and one RGB ConvNeXt-Base classifier (seed 2340). The remaining classifiers must be retrained to reproduce the complete set of training experiments.

Fixed partitions, calibration folds, matched-removal subsets, label maps, configurations and saved outputs are the inputs needed to reproduce the reported comparisons; consult the accompanying software release for available files. Seed-level summaries distinguish fitted-model variability from specimen-bootstrap uncertainty.

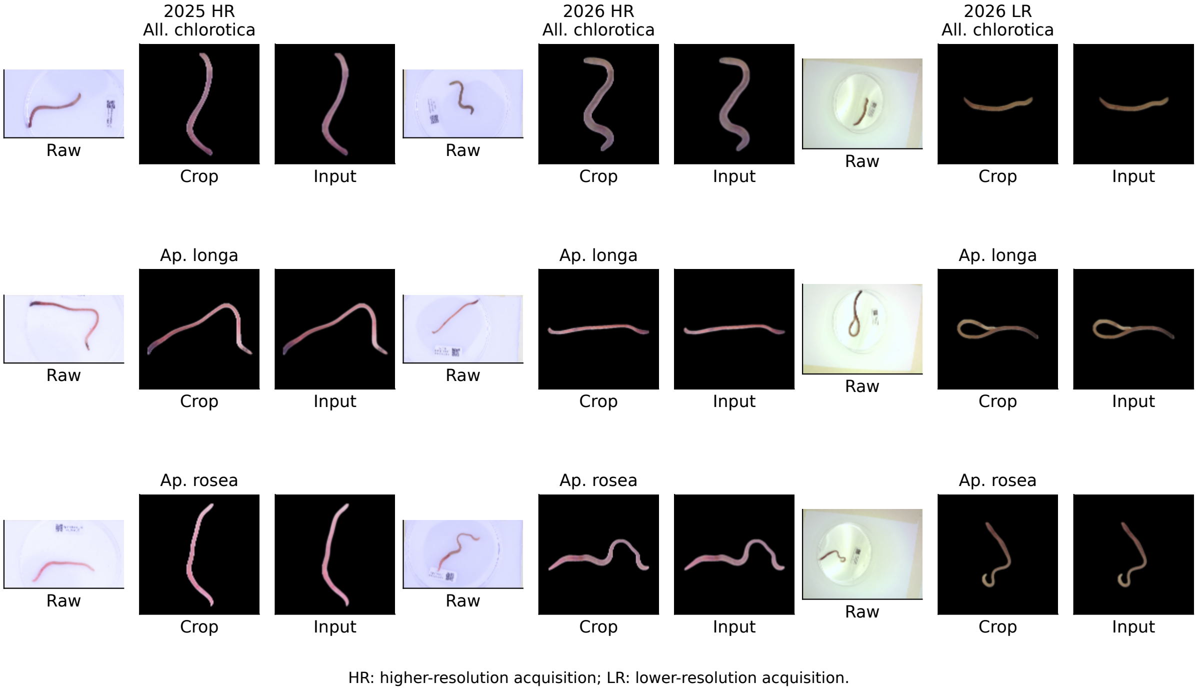


Figure S1: Representative preprocessing checks. Rows show *Allolobophora chlorotica*, *Aporrectodea longa* and *Ap. rosea*; columns show the three acquisition streams (Canon = HR; USB = LR). Within each block, the raw photograph, saved crop and classifier input correspond to the same photograph. ImageNet normalisation is reversed for display. The saved RGB caches agree with bilinear resizing to 224 pixels, and the inspected tensors reconstruct the cached RGB values within numerical precision. These examples document the input pipeline and do not quantify segmentation accuracy.

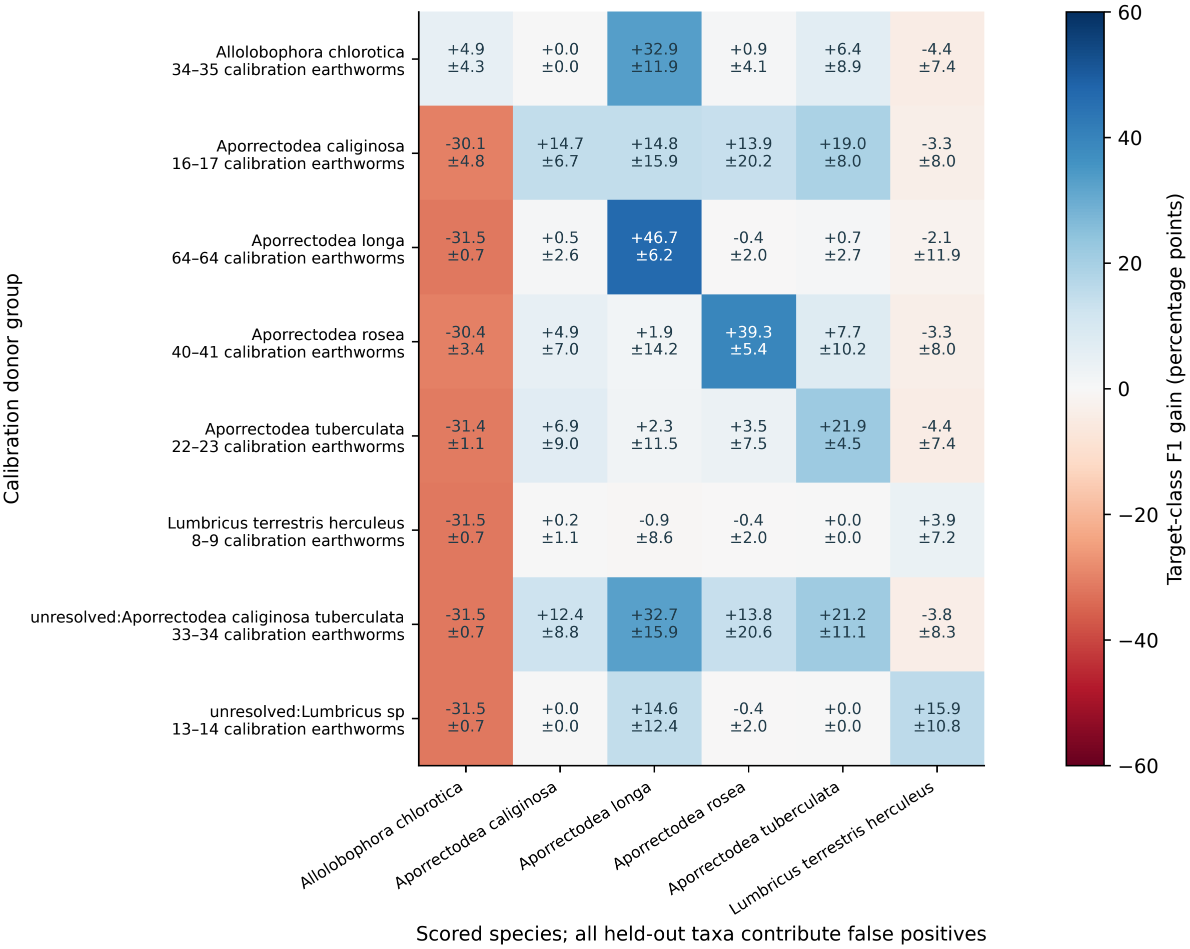


Figure S2: Donor-specific species transfer after rank-eight paired-ridge calibration. Rows indicate calibration donor groups; columns indicate scored species. Cells give mean F1 gains (percentage points) relative to uncorrected LR and seed SD (30 seeds). Each donor map is evaluated on all 234 held-out species-labelled individuals across folds, retaining false positives from other taxa. Diagonal cells use independent individuals of the donor species. Genus-only donors supply paired features without species labels. Donor sizes differ (Table S7).

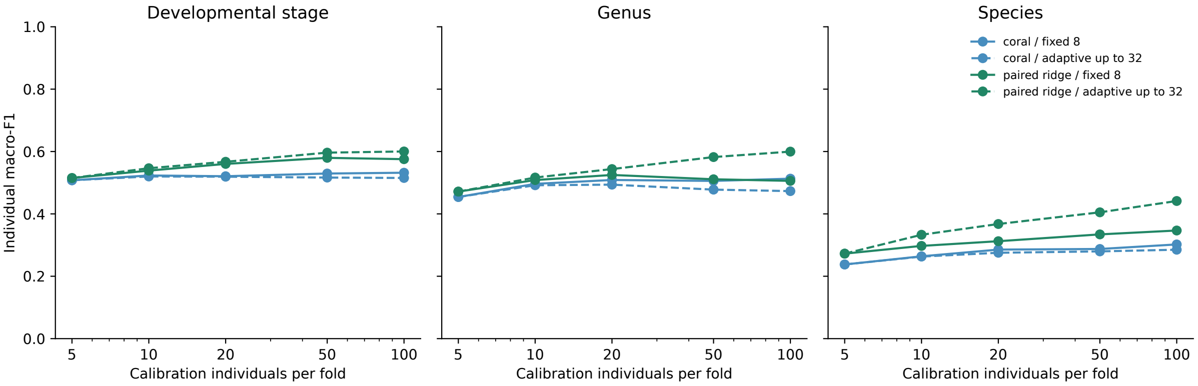


Figure S3: Calibration-rank sensitivity on identical outer folds, model seeds and scoring labels. Solid curves use rank eight; dashed curves use adaptive rank $\min(32, d, 2n - 2)$. Panels show stage, genus and common-six species macro-F1. At five individuals both use rank eight. The PCA basis and map are refitted for every subset.

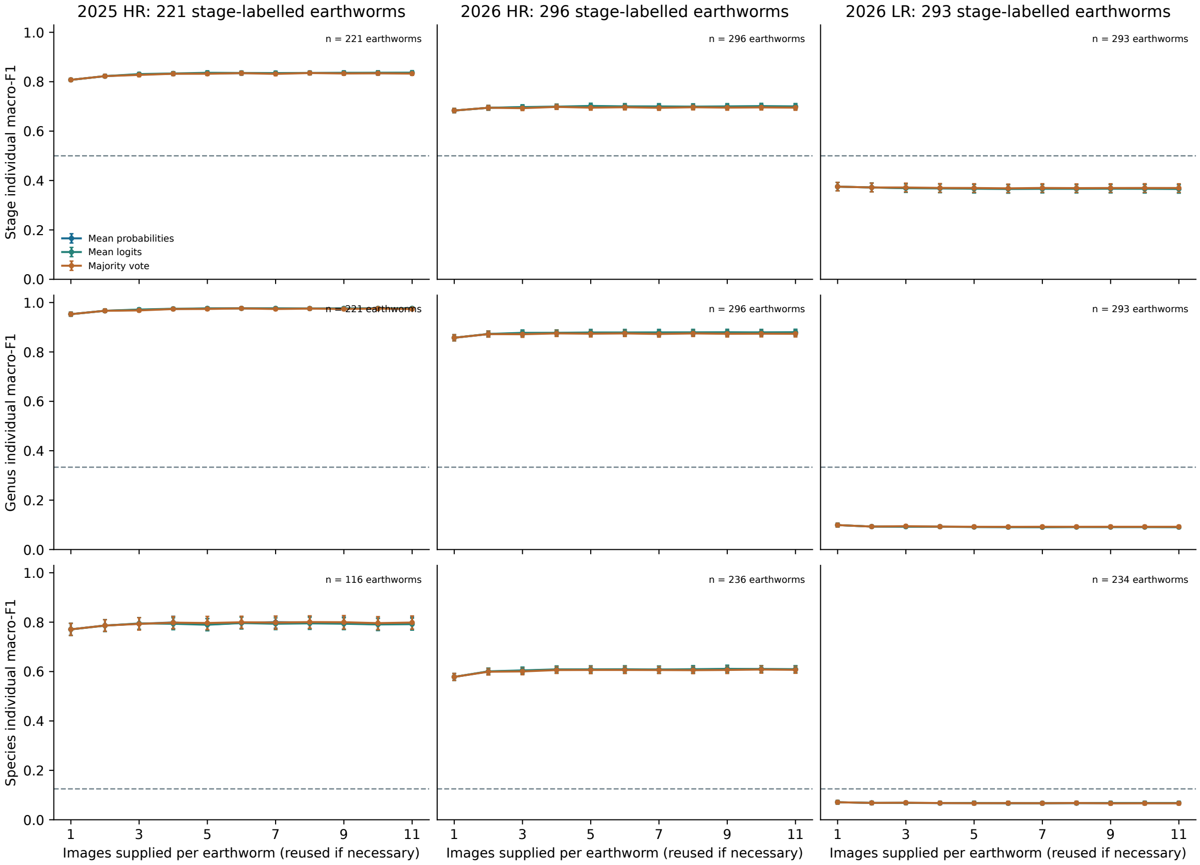


Figure S4: Inference-view sensitivity using one decision per individual. Panels vary the requested number of images and compare majority voting, mean probabilities and mean logits. When fewer unique images exist, photographs are reused according to the recorded procedure. Means average 30 seeds after repeated view sampling; intervals reflect seeds and dotted references indicate nominal $1/K$. The original scoring definitions differ from the primary common-six comparison. Canon = HR; USB = LR.

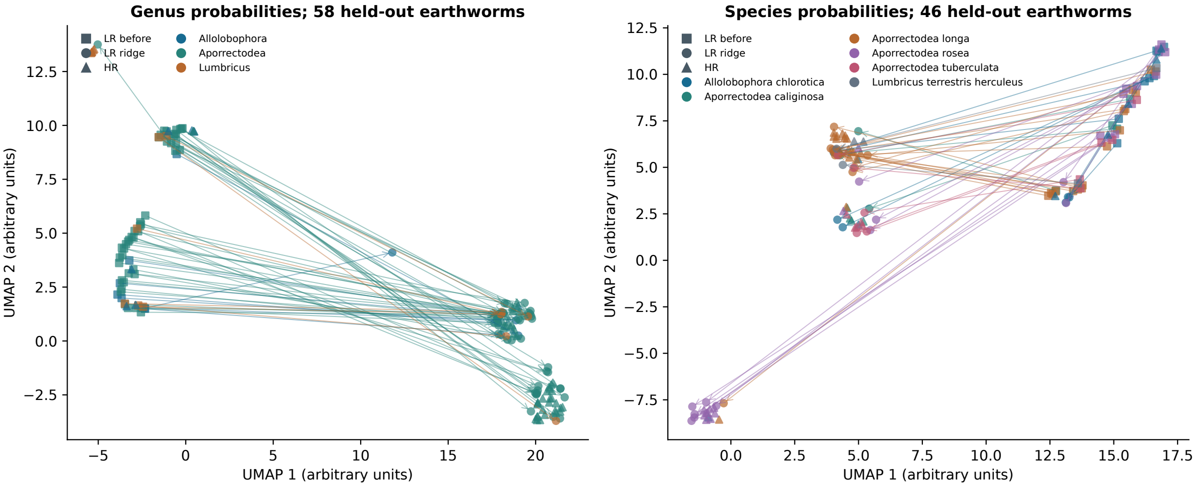


Figure S5: Descriptive UMAP projections of genus and species probability vectors for held-out individuals in fold 1 (validation-selected seed 2340). Squares denote uncorrected LR, circles LR after rank-eight paired ridge, and triangles HR. Arrows connect the same individual before and after correction; colours indicate reference classes. The projection is fitted to unit-normalised uncorrected LR/HR mean probabilities and transforms corrected vectors (15 neighbours, minimum distance 0.1, cosine metric, seed 2026). Apparent distances are qualitative. Canon = HR; USB = LR.

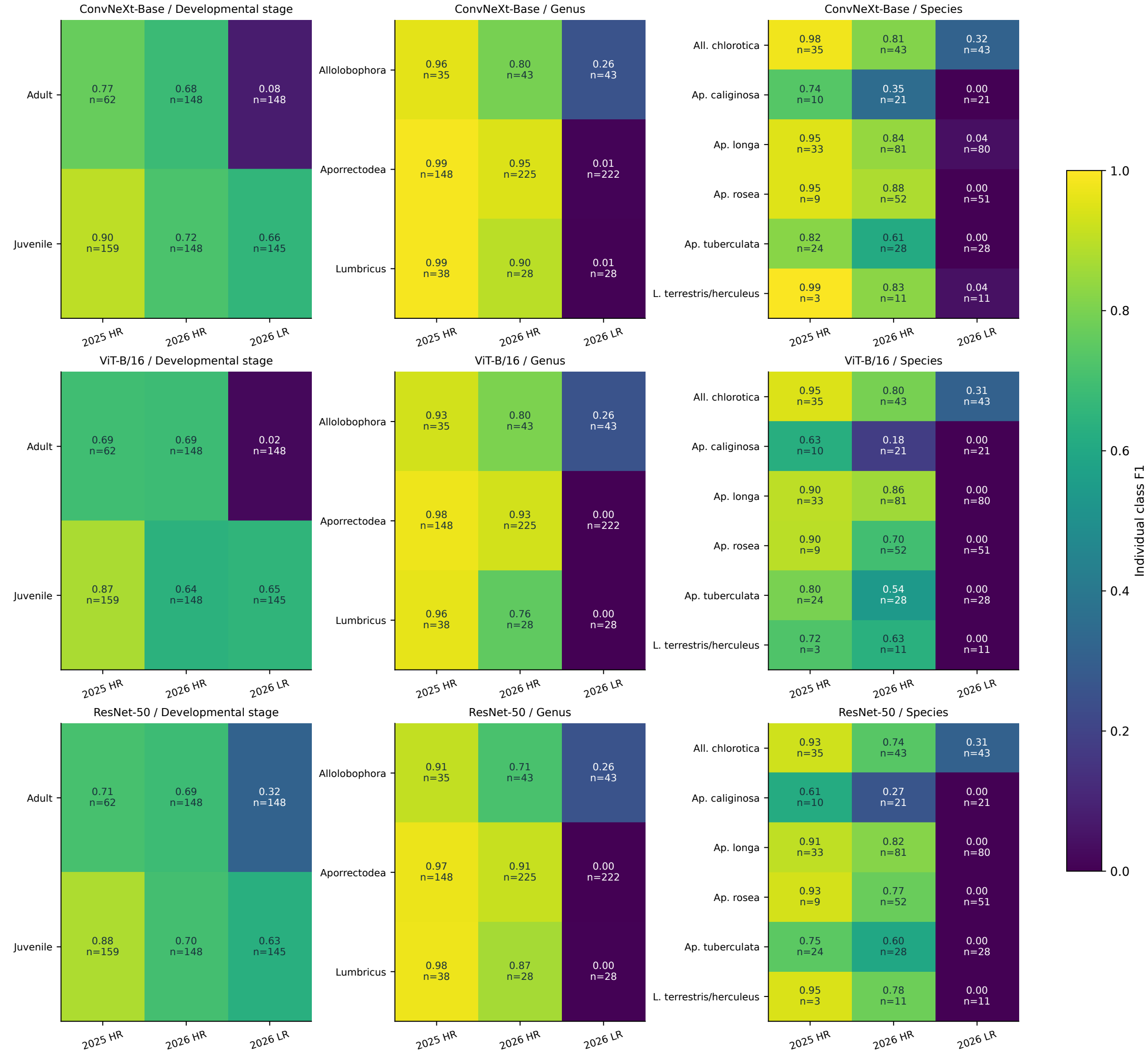


Figure S6: Per-class individual F1 across the three architectures and acquisition streams. Upper cell numbers are 30-seed mean class F1; lower numbers indicate reference-class specimen support. Species scoring uses six common reference labels while retaining eight possible classifier outputs. Other eligible taxa contribute potential false positives. Canon = HR; USB = LR.

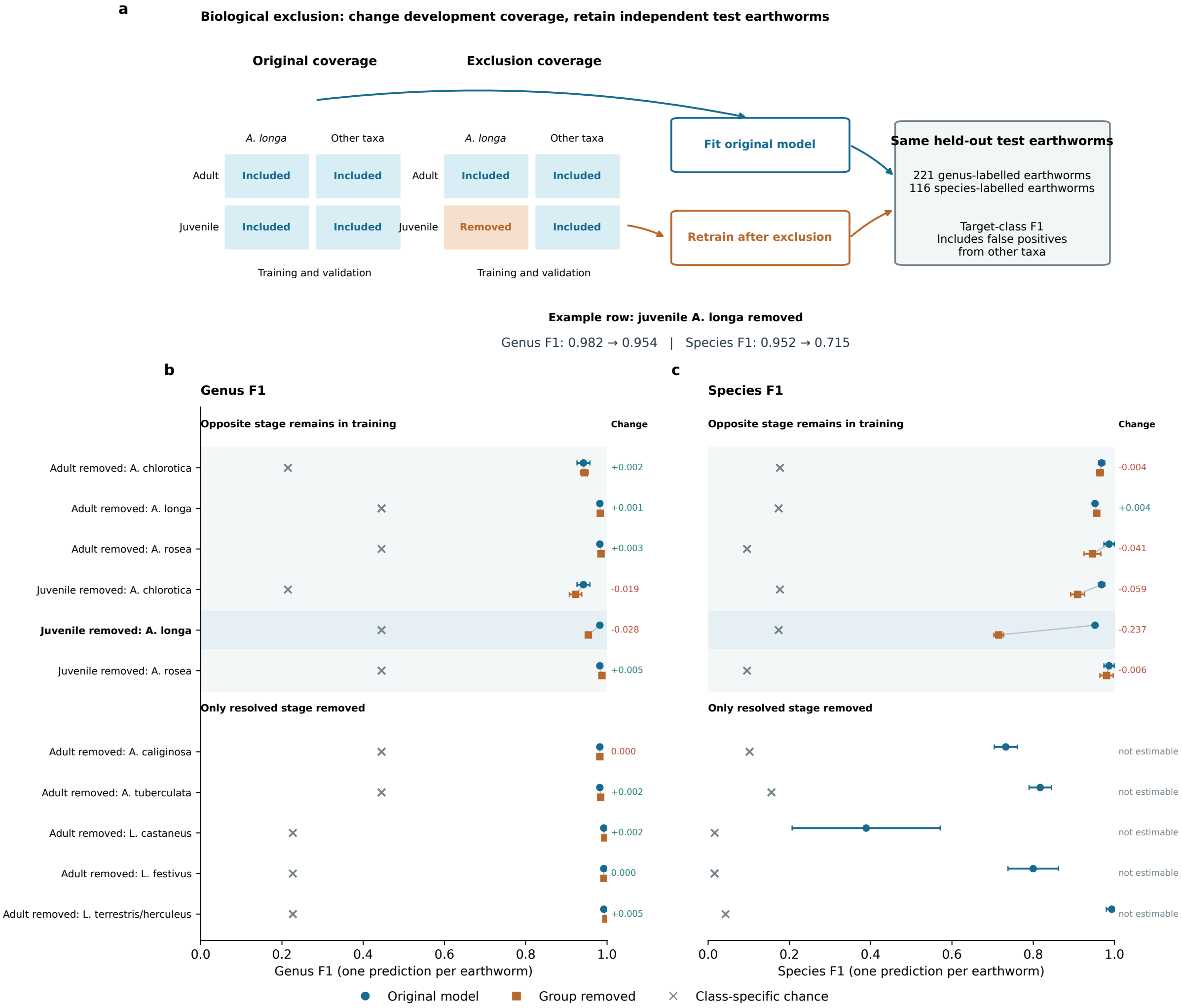


Figure S7: Exploratory development-set exclusions. (a) Original development set versus removal of juvenile *Aporrectodea longa* from both training and validation, keeping test individuals fixed. (b,c) One-versus-rest genus and species F1 on the full eligible test populations (221 and 116 individuals), using majority voting. Circles indicate reference models, squares exclusions and crosses analytic uniform-prediction references. Whiskers are Student-$t$ intervals over 30 seeds. Species outputs removed from the vocabulary are not estimable. These batch-256 experiments change several training-set properties simultaneously and are distinct from the main matched-removal experiment.

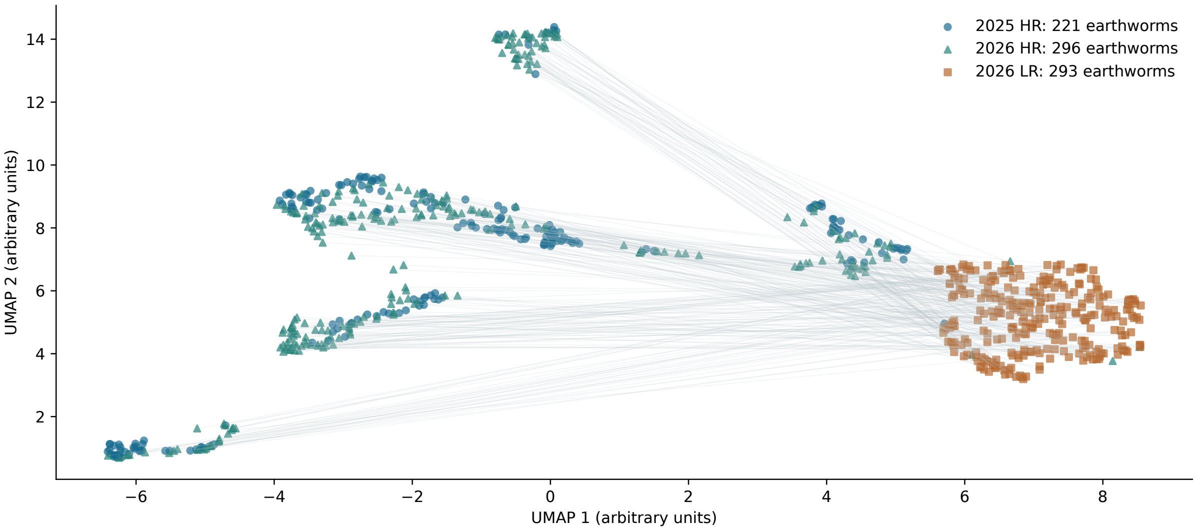


Figure S8: Descriptive UMAP of native ConvNeXt features for validation-selected seed 2340: 221 reference, 296 external HR and 293 LR individuals. Each point is a unit-normalised mean feature vector per individual and acquisition. Lines connect the same 2026 specimen across workflows, not registered poses. UMAP uses 15 neighbours, minimum distance 0.1, cosine metric and seed 2026. Axes and apparent distances are qualitative. Canon = HR; USB = LR.
